# From bacterial growth to viral production: the physiological transformation of an infected cell

**DOI:** 10.64898/2026.12.02.770892

**Authors:** Edward M. O’Keefe, Aparna Kaaraal Mohan, Yan Li, Ruizhe Li, Charlie Wedd, Georgeos Hardo, Somenath Bakshi

**Affiliations:** Natural Sciences, Department of Physics and Astronomy, University of Exeter, Exeter, United Kingdom; Department of Biology, United Arab Emirates University, Al Ain, Abu Dhabi, United Arab Emirates; Department of Engineering, University of Cambridge, Cambridge, United Kingdom

## Abstract

Phage infection transforms a growing bacterial cell into a system supporting viral production. Although infection is conventionally described through stages of the viral life cycle, the accompanying physiological trajectory of the host remains poorly understood. Here, using quantitative time-lapse microscopy, we resolve changes in cellular growth, morphology and intracellular organisation during T7 infection of individual *Escherichia coli* cells. In growing bacteria, the nucleoid and translating ribosomes occupy largely segregated regions of the cytoplasm. During infection, this spatial organisation undergoes substantial reorganisation, with nucleoid lobes condensing into one or two compact regions that appear as low-density, bright foci in phase-contrast images. Nucleoid compaction accompanies growth arrest and the onset of viral capsid production, suggesting a link between intracellular organisation and the redistribution of translational resources towards viral protein synthesis. Introducing competing gene expression under the control of a phage promoter on plasmids of different copy numbers alters the durations of distinct infection stages, revealing the sensitivity of viral progression to resource competition. Together, our findings reveal a complementary host physiological axis of phage infection, linking the functional transformation of the bacterial cell to changes in its physical organisation.

## Introduction

The spatial organisation of a bacterial cell is intimately linked to its physiological function. Despite the absence of conventional membrane-bound organelles, the bacterial cytoplasm is organised into distinct regions supporting different biosynthetic activities. In growing *Escherichia coli*, transcription is localised to the chromosome, whereas much of the translational activity occurs in ribosome-rich regions of the cytoplasm that are spatially segregated from the DNA-rich nucleoid^1,2^. This segregation is maintained in part by entropic interactions between the chromosome and large macromolecular complexes, including translating ribosomes. Perturbations to transcription and translation alter the spatial distributions of these components and the extent of nucleoid compaction^3^. Thus, intracellular organisation is not a static feature of bacterial cells but a dynamic manifestation of their physiological and biosynthetic activities.

Productive bacteriophage infection can impose significant transformation on bacterial physiology: a cell initially organised to support its own growth and reproduction is redirected towards viral reproduction. This functional transformation is analogous to a central challenge in biotechnology, where cellular biosynthetic resources must be redirected from growth towards the production of desired molecules. Bacteriophages represent naturally evolved systems capable of imposing such a redistribution of cellular resources. However, while studies of phages *λ* and SPP1 have shown that viral replication and assembly are spatially organised within infected cells, considerably less is understood about the accompanying transformation of the physiological and physical organisation of the host^4,5^. How does the organisation of a bacterial cell change as its biosynthetic machinery is redirected towards viral production? Does this transformation follow a characteristic physiological trajectory, and how is it coupled to progression through the viral life cycle?

Infection of *Escherichia coli* by the obligate lytic bacteriophage T7 provides an attractive model for addressing these questions. Upon genome entry, host RNA polymerase transcribes early phage genes, including T7 RNA polymerase. Subsequent suppression of host transcription and active transcription of the phage genes by T7 RNA polymerase redirect gene expression towards viral reproduction, while protein synthesis continues to rely on host ribosomes^6,7^. This switch in transcriptional activity, together with the redistribution of translating ribosomes, degradation of host DNA and accumulation of viral material, is likely to have substantial consequences for intracellular organisation.

In our recent work, we resolved the dynamics of individual stages of T7 infection and their relationship with host physiology using single-cell time-lapse microscopy^8^. However, host physiology is not merely an initial condition of infection; it is itself transformed as infection progresses. Here, we combine quantitative single-cell microscopy with perturbations of gene expression to investigate the dynamics of physiological transformation during T7 infection. We identify reproducible changes in cellular growth, morphology and intracellular organisation, and relate these changes to the progression of viral protein production. By introducing competing gene expression under the control of a phage promoter, we further examine the sensitivity of infection dynamics to perturbations in biosynthetic resource allocation. Together, our findings reveal a complementary host physiological axis of phage infection and provide a framework for investigating the interplay between cellular organisation, resource allocation and viral reproduction.

## Results

### The transition from bacterial growth to viral production is accompanied by intracellular reorganisation

To investigate how the physiological transformation of the host accompanies progress through the viral infection cycle, we analysed single-cell time-lapse trajectories of 833 lysing *E. coli* cells infected with a T7 phage variant carrying a capsid expression reporter on its genome (TY009), together with 537 complete uninfected cell cycles from the same acquisition (Figure 1a)^8^. In infected cells, rapid viral takeover halted elongation approximately 10 min before lysis: the median relative elongation rate dropped from 1.60 h^−1^ at 12 min before lysis to 0.06 h^−1^ at 7 min before lysis (Figure 1c). This cessation of bacterial growth was accompanied by an increase in the fluorescence signal from the capsid production reporter (mVenus NB), marking the transition from bacterial growth to viral protein production. Strikingly, this functional transition was accompanied by a pronounced increase in the mean phase-contrast brightness of the cell interior, indicative of changes in the distribution and local density of intracellular material (Figure 1c).

**Figure 1:**
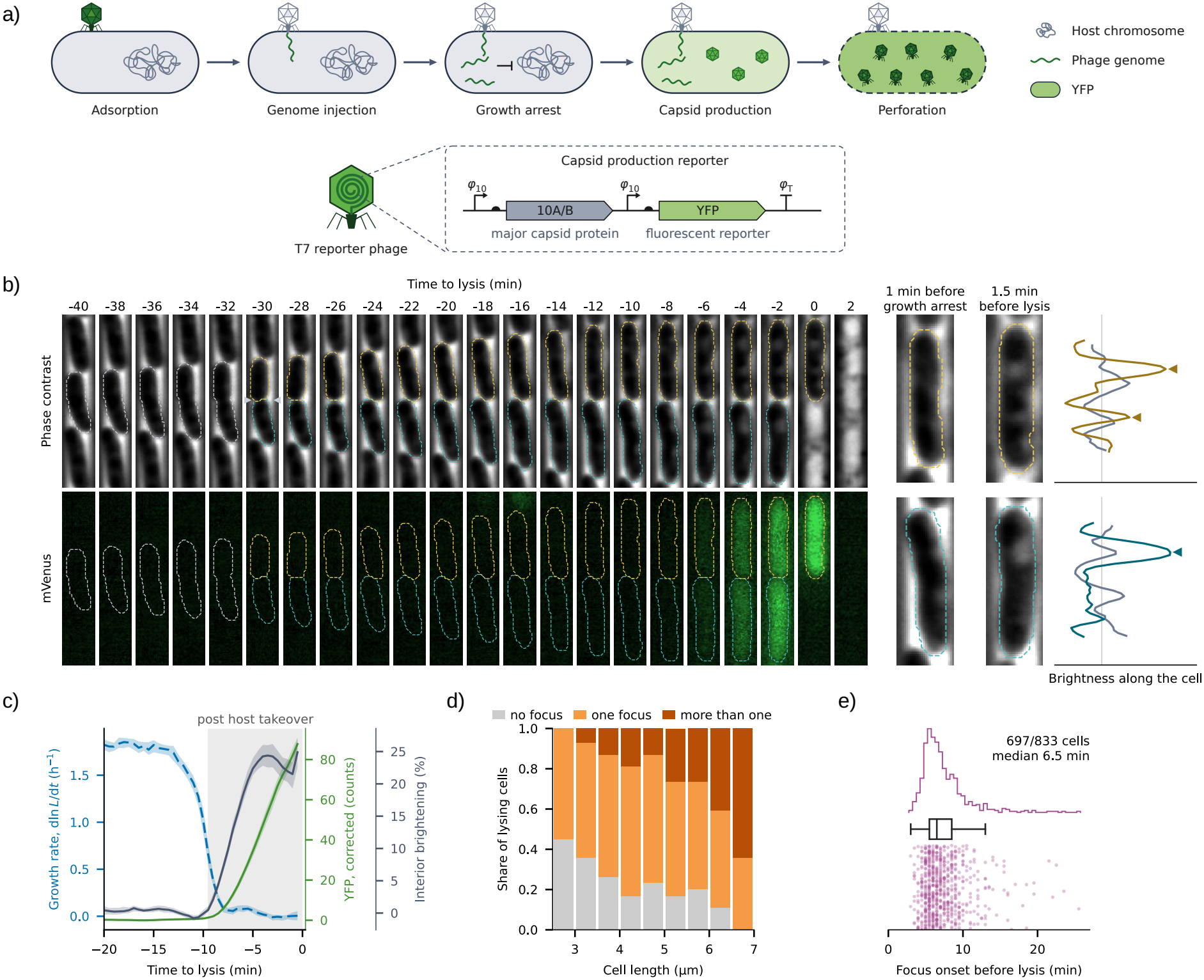
Intracellular foci develop before lysis in T7-infected *E. coli*. (a) T7 infection from adsorption to perforation and the TY009 capsid reporter. The mVenus NB cassette sits downstream of the major capsid gene with its own *ϕ*_10_ promoter. (b) A mother cell (grey outline) and its two daughters (yellow and cyan outlines) in phase contrast and mVenus, shown every 2 min relative to lysis of the lower daughter. Enlarged crops and axial profiles at right show each daughter 1 min before growth arrest and 1.5 min before lysis; coloured arrowheads mark resolved peaks. (c) Population-wide relative elongation rate, YFP, and interior brightening aligned to lysis (medians and 95% trench-level bootstrap confidence intervals; *n* = 833 lysing cells). Grey shading marks the period after median growth arrest (− 9.5 min). (d) Share of lysing cells with no focus, one focus or multiple foci at 1.5 min before lysis, grouped in 0.5 µm length bins. (e) Focus onset times before lysis, showing the distribution, individual cells, median and interquartile range.

Inspection of individual infected cell trajectories showed that interior brightening was structured, with distinct phase-bright foci emerging within infected cells. These foci correspond to regions of lower optical density relative to the surrounding cytoplasm, suggesting a substantial redistribution of intracellular material during infection. Interestingly, infected cells differed in the number of foci they developed. In the example trajectory shown in Figure 1b, two sister cells infected approximately at the same time both ceased elongation and initiated expression of the capsid reporter YFP, yet one of the daughter cells developed two spatially resolved phase-bright foci before lysis, while the other daughter developed one. Applying a peak prominence threshold (derived against uninfected cells) detected a resolved focus in 697 of 833 lysing cells (83.7%), with a median onset time of 6.5 min before lysis (IQR 5.5–8.5 min; Figure 1e).

The number of spatially resolved foci was strongly associated with cell length. At 1.5 min before lysis, the fraction of cells exhibiting multiple foci increased from 7% (10 of 140 cells) in the 3.0–3.5 *µ*m length bin to 26% (30 of 114 cells) in the 5.0–5.5 *µ*m bin and 64% (9 of 14 cells) in the 6.5–7.0 *µ*m bin (Figure 1d). The dependence of focus multiplicity on cell length suggested that the emergence of these low-density regions may be linked to the pre-existing spatial organisation of the bacterial cytoplasm.

Together, these observations reveal that the transition from bacterial growth to viral production is accompanied by a reproducible and spatially structured reorganisation of the host cell interior, which can be resolved independently of fluorescent reporters of viral gene expression.

### Intracellular reorganisation extends beyond the formation of discrete phase-bright foci

The emergence of discrete phase-bright foci represents a pronounced change in the spatial organisation of intracellular material. However, the absence of a resolved focus does not necessarily imply the absence of intracellular reorganisation. To investigate the extent and dynamics of this transformation across the population, we resampled phase-contrast images onto normalised cell coordinates, allowing spatial contrast patterns to be compared across cells of different lengths and shapes (Figures 2a and 2b). Population-level maps confirmed that cells classified with one focus at 1.5 min before lysis (*n* = 490) developed a single principal bright domain near the cell interior, whereas cells with multiple foci (*n* = 145) formed two clearly separated bright domains along the cell axis (Figures 2c and 2d).

**Figure 2:**
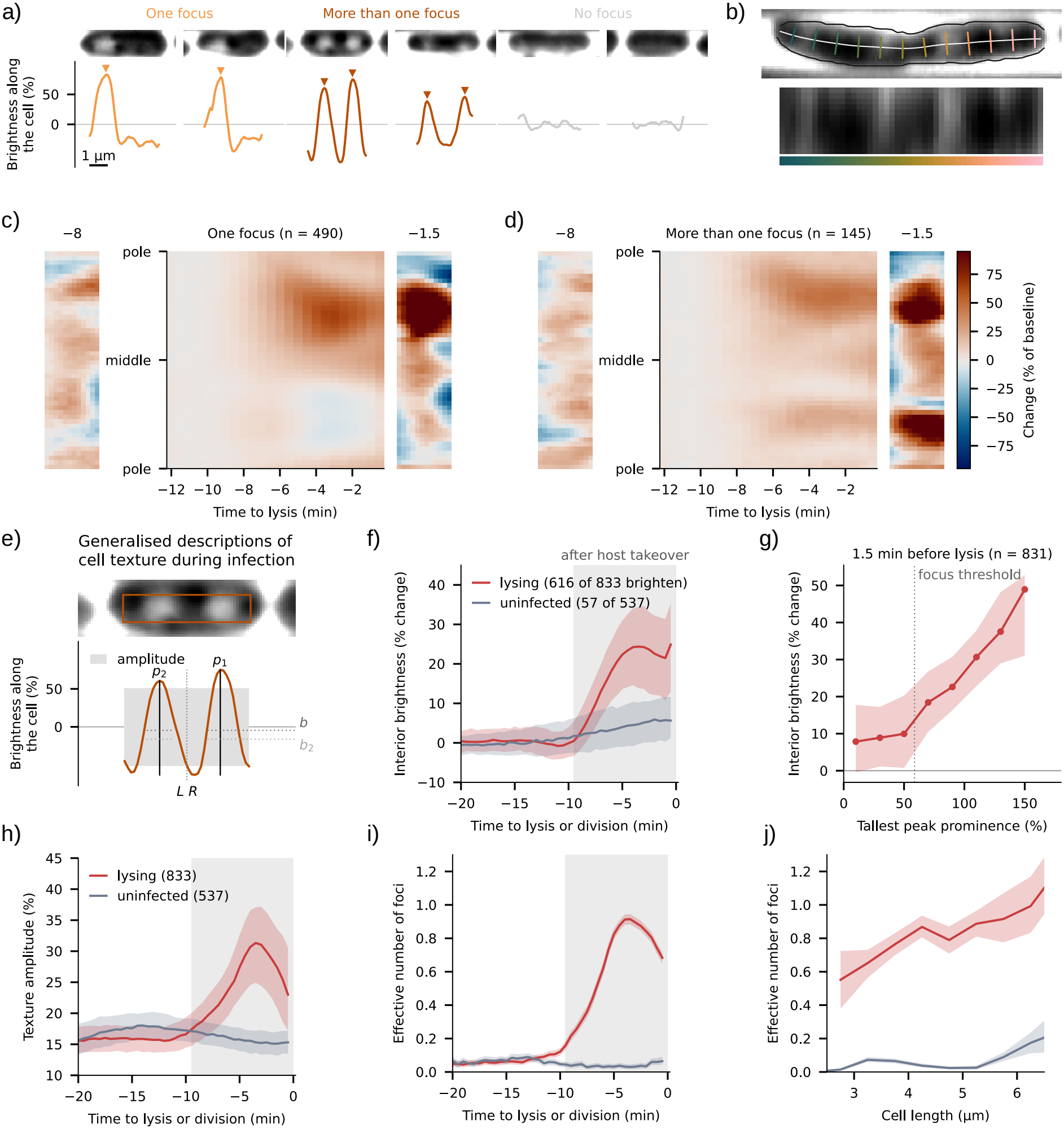
Spatial contrast patterns during infection. (a) Representative cells with one focus, multiple foci or no focus at 1.5 min before lysis, with axial phase-contrast profiles. Arrowheads mark counted peaks. Scale bar, 1 µm. (b) Phase contrast sampled on a normalised grid along the cell centreline (every fourth row shown) and the resulting cell map. (c) Population-level phase-contrast change in cells with one focus, during the infection cycle. Flanking maps show one cell at 8 and 1.5 min before lysis. (d) As in (c), for cells with multiple foci. (e) Example cell (orange box marks the measured interior) and axial profile illustrating texture amplitude (grey band), peak prominences *p*_1_ and *p*_2_, focus thresholds *b* and *b*_2_, and cell halves *L* and *R*. (f) Interior brightness as percentage change from baseline, aligned to lysis (or division for uninfected cells; medians and IQR shown). (g) Interior brightness versus tallest peak prominence at 1.5 min before lysis (medians and interquartile ranges in 20% bins). The dotted line marks the focus threshold. (h) Texture amplitude as a percentage of baseline brightness (medians and interquartile ranges), aligned to the moment of lysis. (i) Mean effective number of foci (95% cell-level bootstrap confidence bands), aligned to the moment of lysis. Grey shading in (f), (h) and (i) starts at median growth arrest. (j) Mean effective number of foci by cell length (0.5 µm bins; 95% bootstrap confidence bands), comparing lysing cells at 1.5 min before lysis with uninfected cells.

Quantifying the mean interior brightness separately from the local peak prominence revealed that diffuse cytoplasmic brightening occurred even when no discrete focus crossed the threshold. Overall, 616 of 833 lysing cells (74%) showed sustained interior brightening, compared with 57 of 537 uninfected cell cycles (11%; Figure 2f). At 1.5 min before lysis, even cells below the focus threshold were still brightened by a median of 8–9% above uninfected cells, and brightening within cells continues to increase steadily with peak prominence (Figure 2g), implying that most cell brightening is concentrated within the foci, rather than being diffuse.

Spatial contrast also evolved non-monotonically in the final minutes before rupture. Both texture amplitude (root-mean-square contrast across the interior) and a continuous measure of focus multiplicity, which we term the effective number of foci, rose sharply after growth arrest, peaked at 3.5 min before lysis and declined slightly over the final frames, while mean interior brightness stayed elevated (Figures 2h and 2i). In uninfected cells approaching division, both texture metrics remained near baseline. Consistent with the discrete focus counts, the effective number of foci at 1.5 min before lysis increased steadily with cell length (Figure 2j).

Together, these observations reveal that intracellular reorganisation during T7 infection is a widespread and dynamically evolving feature of the host physiological transformation. The emergence of spatially distinct low-protein-density regions, whose number depends on cell length, raises the possibility that this reorganisation reflects changes in the spatial arrangement of the nucleoid and the surrounding ribosome-rich cytoplasm.

### Nucleoid compaction underlies the emergence of phase-bright intracellular foci

In growing *E. coli*, the spatial segregation of the nucleoid and translating ribosomes results in a lower protein concentration and refractive index within the nucleoid region than in the surrounding ribosome-rich cytoplasm^1,2^. We therefore hypothesised that the emergence of phase-bright intracellular foci during infection reflects a reorganisation of the nucleoid and its surrounding cytoplasm. To investigate this, we followed TY009 infection in cells expressing the nucleoid-associated protein HupA labelled with mCherry, simultaneously tracking intracellular organisation and viral protein production (Figure 3a).

**Figure 3:**
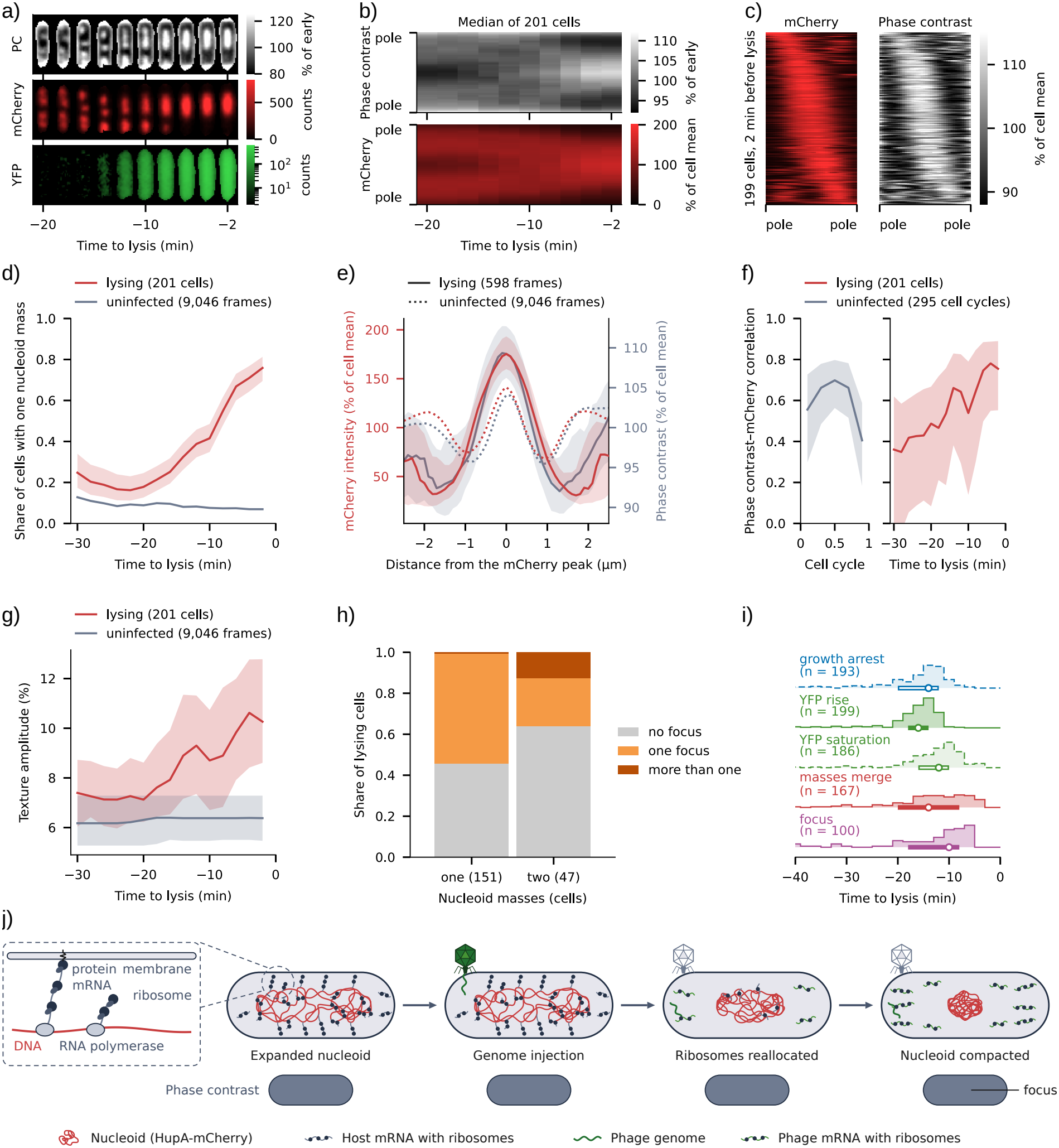
Phase-contrast foci form over compacted HupA-labelled DNA. (a) A HupA-mCherry cell in phase contrast (PC), mCherry and YFP from 20 to 2 min before lysis, sampled every 2 min. (b) Median axial profiles over time in lysing cells. Phase contrast is normalised to early baseline and mCherry to the cell mean. (c) Matched axial profiles at 2 min before lysis, ordered by mCherry peak position. (d) Share of cells with one nucleoid mass in lysing cells (95% Wilson confidence band) compared with uninfected cells of similar length. (e) Axial profiles centred on the mCherry peak over the last 6 min before lysis (solid medians and interquartile bands) and in uninfected cells of similar length (dotted medians). (f) Axial Pearson correlation between phase contrast and mCherry (medians and interquartile ranges) across the cell-cycle in uninfected cells and before lysis in infected cells. (g) Texture amplitude before lysis (medians and interquartile ranges) in lysing cells and uninfected cells of similar length. (h) Focus counts at 2 min before lysis grouped by cells with one or two nucleoid masses. (i) Event times before lysis for growth arrest, YFP rise, YFP saturation, nucleoid merging (“masses merge”) and focus onset. Points and bars mark medians and interquartile ranges. (j) Proposed mechanism linking ribosome reallocation towards phage transcripts to nucleoid compaction and phase-bright focus formation.

During infection, the initially extended distribution of HupA-mCherry became increasingly concentrated into compact regions that spatially coincided with the emerging phase-bright foci. Population-level analysis of axial intensity profiles revealed a close spatial correspondence between the two signals, with the strongest phase-contrast peak located a median distance of 0.14 µm from the nearest HupA-mCherry peak shortly before lysis (Figures 3b and 3c). Comparison with uninfected cells of similar lengths revealed that infection increased the prevalence of cells exhibiting a single central nucleoid mass (Figure 3d). Interestingly, even uninfected cells exhibited a weak phase-contrast maximum over the nucleoid, which became substantially more pronounced during infection (Figure 3e). Accordingly, the spatial correlation between phase-contrast intensity and HupA-mCherry fluorescence increased sharply over the final 10 min before lysis, alongside the increase in intracellular texture amplitude (Figures 3f and 3g).

The spatial organisation of the nucleoid also helped explain the variability in focus multiplicity observed during infection. At 2 min before lysis, multiple phase-bright foci were detected in only 1 of 151 cells exhibiting a single nucleoid mass, compared with 6 of 47 cells exhibiting two nucleoid masses (Figure 3h). Furthermore, paired measurements within individual cells revealed that the merging of nucleoid masses and the emergence of phase-bright foci were closely associated in time, with a median separation of 1 min between the two events (Figure 3i).

Together, these observations suggest that the phase-bright foci emerging during T7 infection represent an accentuation of the spatial segregation between DNA-rich and protein-rich regions of the bacterial cytoplasm. We propose that the redirection of transcriptional and translational activities towards viral production alters the physical interactions that maintain nucleoid organisation in growing bacteria, resulting in nucleoid compaction and the emergence of spatially confined regions of low macromolecular density (Figure 3j).

### Intracellular reorganisation accompanies the progressive takeover of host translational resources

If nucleoid compaction during infection arises from the redistribution of host ribosomes from chromosomal mRNAs to phage transcripts, we would expect the emergence of phase-bright foci to be associated with the progressive engagement of the host translational machinery in viral protein synthesis. To examine this relationship, we quantified the timing of four events within individual infection trajectories: growth arrest, the onset of capsid-reporter expression, the establishment of steady viral protein production (defined as the reporter production rate reaching and remaining above 80% of its steady late-infection value), and the emergence of phase-bright foci (Figure 4a).

**Figure 4:**
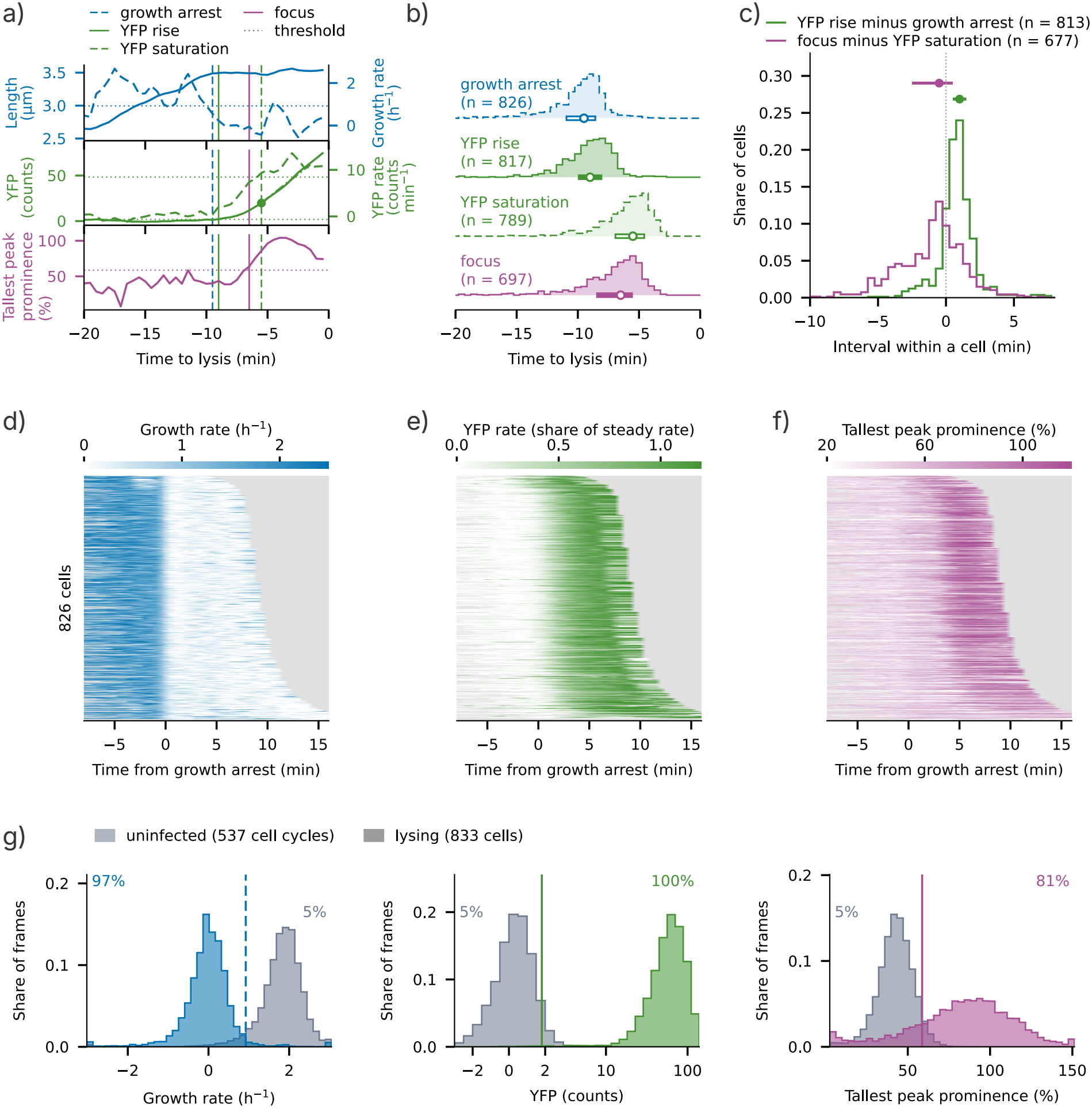
Timing of growth arrest, late viral protein synthesis and focus formation. (a) Single infected cell showing cell length (solid) and relative elongation rate (dashed), capsid reporter YFP (solid) and YFP production rate (dashed), and tallest peak prominence. Vertical lines mark event calls and horizontal dotted lines mark thresholds. YFP saturation (green dot) marks the start of at least 2 min at or above 80% of the cell’s steady late-infection production rate. (b) Event time distributions relative to lysis in 0.5 min bins, with medians and interquartile ranges below each distribution. (c) Within-cell paired intervals for YFP rise minus growth arrest and focus onset minus YFP saturation, with medians and interquartile ranges above. Positive values place YFP rise after growth arrest or focus onset after YFP saturation. (d) Relative elongation rate aligned to growth arrest and ordered by arrest-to-lysis duration. Grey marks times after lysis. (e) Capsid reporter YFP production rate normalised to each cell’s steady late-infection rate, aligned and ordered as in (d). (f) Tallest peak prominence, aligned and ordered as in (d). (g) Frame-level distributions of relative elongation rate, corrected YFP and tallest peak prominence in uninfected cells and lysing cells (4.5 to 1.5 min before lysis). Percentages give the share of frames past each threshold (below for growth rate; above for YFP and peak prominence). Data are from the dataset in Figure 1.

Across the population, growth arrest occurred a median of 9.5 min before lysis, followed closely by the onset of capsid-reporter expression (9.0 min). Phase-bright foci emerged later during infection (6.5 min before lysis), close to the establishment of steady viral protein production (5.5 min before lysis; Figures 4b and 4d to 4g).

Paired measurements within individual cells further resolved the temporal relationship between these events (Figure 4c). Capsid-reporter expression became detectable a median of 1.0 min after growth arrest. The close temporal association between these events suggests that the onset of late viral protein synthesis marks a critical stage of host takeover, at which the redirection of biosynthetic resources towards viral production is accompanied by the cessation of bacterial growth.

Phase-bright foci emerged a median of 3.0 min after growth arrest, indicating that the pronounced spatial reorganisation of the host cell interior develops after this initial functional transition. Notably, focus onset closely coincided with the establishment of steady viral protein production, preceding it by a median of 0.5 min (IQR of the paired time difference: −2.5 to +0.5 min). The approach to a steady viral protein production rate may reflect the progressive saturation of the available pool of host ribosomes by abundant viral transcripts. The accompanying redistribution of translational activity away from host chromosome-associated transcripts could promote nucleoid compaction and accentuate the spatial segregation between the nucleoid and ribosome-rich cytoplasm.

Together, these observations suggest that the cessation of bacterial growth and the physical reorganisation of the host cell interior represent temporally distinct stages of viral takeover, associated with the onset of late viral protein production and the subsequent engagement of the host translational machinery in sustained viral protein synthesis, respectively.

### Competition for biosynthetic resources alters the timescale of host physiological transformation

The temporal association between intracellular reorganisation and the establishment of steady viral protein production suggests that the physical transformation of the host is coupled to the redistribution of its biosynthetic resources. To investigate this relationship, we introduced an additional demand on the host biosynthetic machinery that was activated by the phage’s own transcriptional programme. We expressed mVenus NB under the control of the T7 *ϕ*_10_ promoter on either a low-copy plasmid (pSC101, approximately 5 copies per cell) or a high-copy plasmid (pBSII, approximately 500 copies per cell; Figure 5a). Plasmid-free, pSC101 and pBSII cells were grown in parallel lanes of the same microfluidic device and infected with a T7 phage carrying a CFP capsid-production reporter (TY013). Prior to phage arrival, all three strains exhibited similar growth rates (2.64–2.69 doublings per hour), indicating that the plasmids imposed little detectable growth burden in the absence of infection.

**Figure 5:**
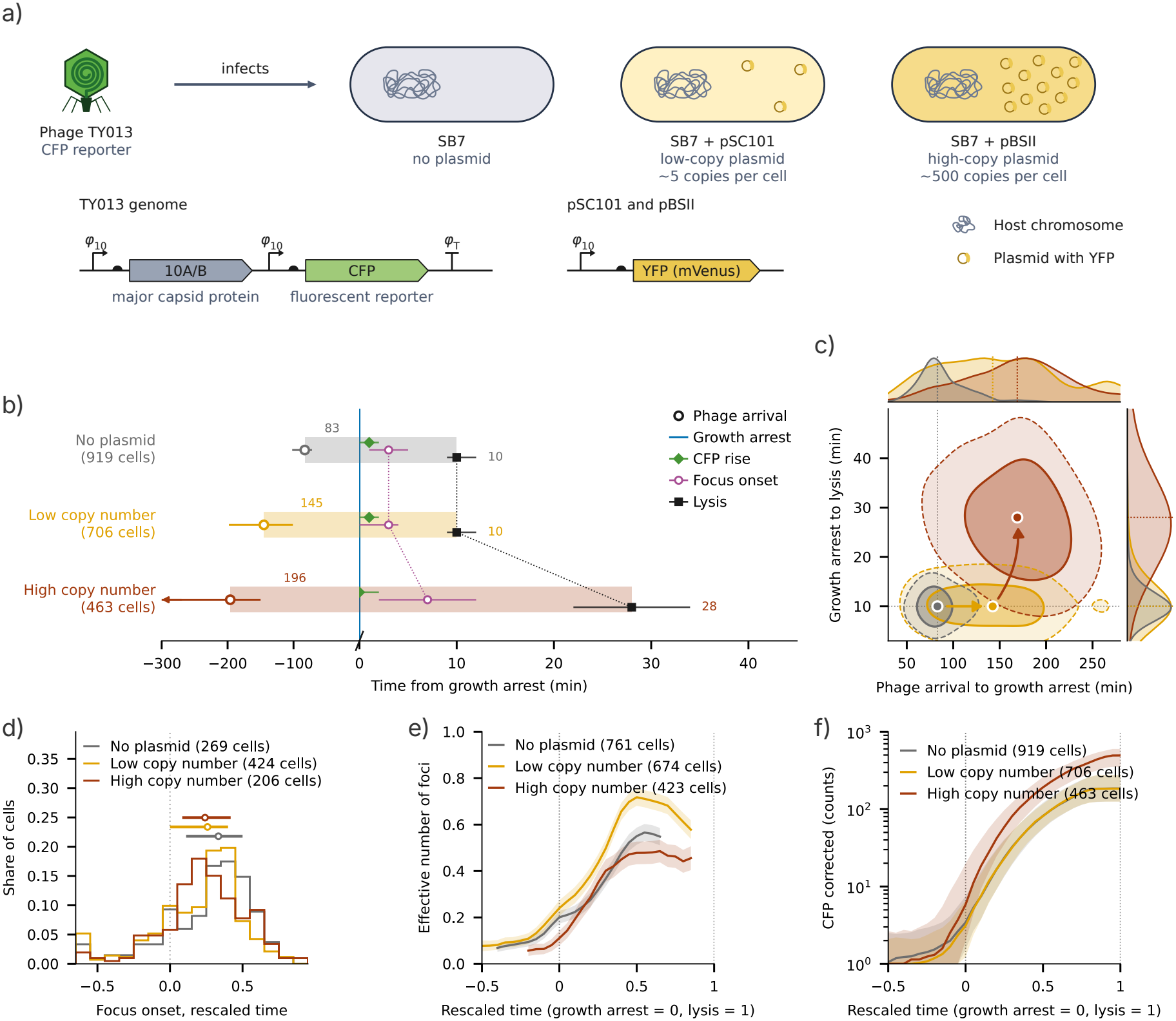
Competing phage-promoter expression separates pre-takeover delay from post-arrest kinetics. SB7 cells carrying no plasmid, low-copy pSC101 or high-copy pBSII were infected with the CFP capsid-reporter phage TY013. (a) TY013 genome construct (CFP behind a *ϕ*_10_ promoter downstream of the major capsid gene) and the three host strains; both plasmids express mVenus (YFP) from a *ϕ*_10_ promoter. (b) Infection timeline aligned to growth arrest (0). Left: Kaplan–Meier median and interquartile range from phage arrival to growth arrest, including right-censored cells remaining intact at the end of imaging (arrow indicates upper quartile not reached in pBSII). Right: medians and interquartile ranges for CFP rise, focus onset and lysis. Note the different timescales on either side of growth arrest. (c) Joint distribution of pre-takeover (arrival to arrest) and post-arrest (arrest to lysis) intervals per lysing cell, showing 50% (solid) and 80% (dashed) density contours, marginal distributions (top and right), medians (points). (d) Focus onset in rescaled time (growth arrest = 0, lysis = 1), with medians and interquartile ranges above. (e) Mean effective number of foci in rescaled time (shaded bands show *±*2 s.e.m.). (f) Capsid reporter CFP in rescaled time on a log scale (medians and interquartile ranges).

Introducing competing phage-directed gene expression revealed distinct sensitivities of the pre- and post-arrest phases of infection to biosynthetic competition (Figure 5b). The median interval between phage arrival and growth arrest increased from 83 min in plasmid-free cells to 145 min in pSC101 cells and 196 min in pBSII cells. Furthermore, 41% of cells in the pBSII condition remained intact at the end of imaging, compared with 2–3% in the other two conditions. Despite the prolonged interval preceding growth arrest, pSC101 cells exhibited remarkably similar post-arrest kinetics to plasmid-free cells, with capsid-reporter expression becoming detectable 1 min after growth arrest and lysis occurring 10 min after arrest in both conditions. In contrast, pBSII cells exhibited a 2.8-fold increase in the arrest-to-lysis interval, to 28 min, with capsid-reporter expression already detectable at growth arrest. Thus, whereas low-copy plasmid expression predominantly affected the transition towards viral production, high-copy plasmid expression altered the timescales of both the transition and the subsequent production phase (Figure 5c).

We next examined whether the physical transformation of the host cell interior was similarly affected by the prolonged infection cycle. The median time between growth arrest and focus onset increased from 3 min in plasmid-free and pSC101 cells to 7 min in pBSII cells. However, upon rescaling individual infection trajectories between growth arrest (0) and lysis (1), the timing of focus formation was broadly conserved across all three conditions (Figure 5d). Similarly, the effective number of foci exhibited a comparable temporal progression in rescaled time, despite the substantial differences in absolute infection duration (Figure 5e). These observations suggest that intracellular reorganisation is coupled to the progression of infection rather than governed by a fixed timescale following growth arrest.

Interestingly, whereas capsid-reporter accumulation was similar in plasmid-free and pSC101 cells, reporter levels at lysis were approximately 2.7-fold higher in pBSII cells (Figure 5f). This increase was comparable to the 2.8-fold extension of the arrest-to-lysis interval, suggesting that the prolonged production phase was not simply a consequence of a proportionate reduction in late viral protein synthesis.

Together, these observations reveal that competing demands on the cellular biosynthetic machinery can substantially alter the timescale of viral progression while preserving the relative temporal organisation of the accompanying physical transformation of the host. The conservation of this relationship supports the view that intracellular reorganisation is an integral feature of the transition from bacterial growth to viral production.

## Discussion

In this study, we quantify how lytic bacteriophage T7 transforms the physical organisation of its *E. coli* host across individual infection cycles. Time-resolved single-cell tracking is essential for dissecting this transition: asynchronous infection onset and cell-to-cell kinetic variability blur intermediate stages in bulk measurements^8–10^, while following viral reporters alone leaves the accompanying physical state of the host cytoplasm unresolved. By measuring elongation, intracellular phase-contrast texture, HupA-labelled DNA and late viral gene expression in the same cells, we show that T7 takeover drives a reproducible sequence of host transitions: abrupt elongation arrest, diffuse interior brightening, emergence of phase-bright foci over concentrated DNA and eventual lysis (Figures 1 to 4). When competing gene expression from a plasmid-borne phage promoter is introduced, it stretches the infection cycle nearly threefold, focus formation shifts in proportion and stays anchored to the same relative stage between growth arrest and lysis (Figure 5).

Our optical and fluorescence measurements point to a straightforward physical origin for phase-bright foci. Positive phase-contrast microscopy maps local refractive-index differences onto image brightness, so compartments with lower macromolecular dry-mass density appear brighter than denser cytoplasm^11,12^. In rapidly growing *E. coli*, the DNA-rich nucleoid excludes bulky translating ribosomes and consequently maintains a lower protein concentration and refractive index than the ribosome-rich cytoplasm around it^1,2^. Consistent with this baseline segregation, even uninfected cells exhibit a weak local phase-contrast maximum over the nucleoid peaks (Figure 3e). T7 takeover amplifies that contrast gradient until the condensed DNA region stands out as a discrete bright focus (Figure 3). In growing cells, active host transcription and coupled membrane insertion (transertion) tether the chromosome towards the cell envelope and keep the nucleoid expanded, whereas disrupting transcription or translation releases those tethers and allows entropic repulsion from ribosomes to compact the DNA^3,13–15^. Early T7 proteins such as gp0.7 and gp2 shut off the host’s RNA polymerase^6,16,17^, while T7 RNA polymerase floods the cytoplasm with late phage transcripts that recruit host ribosomes away from chromosomal mRNAs^7^. Much as translation-halting antibiotics, such as chloramphenicol, collapse the nucleoid into a dense central core surrounded by excluded ribosomes^3,15^, we propose that redirecting ribosomes away from the genome and towards phage transcripts intensifies DNA-ribosome phase separation and expels protein from the compacted core (Figure 3j). Additionally, changes in cytoplasmic crowding and fluidity as translation is rewired may further reinforce this segregation as the cytoplasm transitions to a glassy state^18,19^.

At the same time, our quantitative maps refine what the focus phenotype represents, and warn against reducing intracellular reorganisation to binary classifications or thresholded detections. For example, the interior brightness rose by 8–9% even in infected cells whose tallest axial peak stayed below the focus threshold (Figure 2g), showing that diffuse cytoplasmic thinning or sub-resolution contrast changes accompany takeover across the population. Cell geometry also shapes whether contrast concentrates into one region or several: longer cells more frequently developed multiple foci (Figures 1d and 2j), reflecting both segregated sister nucleoids in longer hosts before infection^20^ and the larger axial separation needed to resolve adjacent peaks optically^21^. Interpreting the HupA-mCherry signal also requires care, because HupA binds DNA without sequence specificity^20^. During lytic development, T7 phage is expected to degrade the host chromosome via its gp3 endonuclease and gp6 exonuclease while synthesising large pools of viral genomes^22–24^. Early central enrichment of HupA likely captures collapse of the host chromosome as host transcription ceases, whereas later signal and the decline in texture amplitude and effective focus count over the final 3.5 min before lysis (Figures 2h and 2i) may reflect progressive chromosomal digestion or viral DNA packaging into procapsids. Distinguishing host chromosomal remnants from newly replicated phage DNA will require sequence-specific labelling.

Pairing events within individual trajectories links this physical reorganisation directly to the saturation of host translational capacity. Elongation arrest, driven by early host shutoff and division-inhibiting phage factors such as gp0.4 and gp2^16,25,26^, occurred a median of 9.5 min before lysis and preceded capsid production by 1.0 min (Figures 4b and 4c). Focus onset followed growth arrest by 3.0 min and coincided closely with the transition of capsid reporter synthesis to its steady late-infection rate (a difference of 0.5 min; Figure 4c), as well as with central HupA enrichment (median difference of 1 min; Figure 3i). The convergence of focus onset with steady-state late-protein production fits a ribosome-reallocation mechanism: capsid synthesis reaches a rate ceiling once abundant phage mRNAs saturate the host ribosome pool, which corresponds to the same point at which ribosomes are largely cleared from host chromosomal transcripts.

Our plasmid perturbation experiment shows that competing phage-promoter expression can shift the pre-takeover and post-arrest intervals independently (Figures 5b and 5c). Introducing mVenus NB behind a T7 *ϕ*_10_ promoter on either low-copy pSC101 or high-copy pBSII lengthened the time from phage arrival to growth arrest, from 83 min in plasmid-free cells to 145 min in pSC101 and 196 min in pBSII-carrying cells. Because T7 relies on the first molecules of T7 RNA polymerase to pull the remainder of its genome into the cell, even roughly five copies of a strong *ϕ*_10_ promoter on pSC101 outnumber a single incoming phage genome and may titrate early polymerase, lowering the probability that an encounter establishes takeover; across multiple infection rounds in the microfluidic lane, even a modest drop in establishment efficiency may compound into a large delay before takeover. After growth arrest, the two copy numbers diverge sharply: low-copy pSC101 leaves the arrest-to-lysis window unchanged at 10 min, whereas high-copy pBSII stretches it nearly threefold to 28 min and left a large fraction of cells intact at the end of imaging. In pSC101 cells, once phage genome replication takes off, the roughly five plasmid copies are quickly outnumbered by replicating viral templates, whereas hundreds of copies of a strong *ϕ*_10_ promoter on pBSII impose a sustained sink on T7 RNA polymerase and host ribosomes.

Two features of the high-copy perturbation constrain how intracellular reorganisation and lysis couple to phage biosynthesis. First, although focus onset moved later in absolute time in pBSII (7 min versus 3 min after arrest), the onset distributions overlapped closely across all three hosts once the infection timeline is rescaled from growth arrest to lysis (Figures 5d and 5e). Focus formation therefore tracks the pace of viral biosynthesis rather than a fixed host timer triggered at growth arrest. Second, capsid reporter accumulated to higher levels in pBSII than in plasmid-free or pSC101 cells at equivalent points along the rescaled timeline (Figure 5f). A stretched post-arrest window gives the capsid reporter more time to accumulate before rupture, so this elevation implies that lysis is delayed more strongly than protein accumulation driven by *ϕ*_10_, pointing to a downstream assembly bottleneck or turnover-limited threshold in the lytic pathway.

Finally, because growth arrest, interior brightening, and phase-bright foci are read directly from phase-contrast images, they establish a label-free axis for phenotyping viral infection without modifying either the phage or the host, making it suitable where tracking wild-type or clinical phage isolates without reporter construction is a practical necessity. Whether analogous optical transitions appear across phages with different takeover strategies, including phages that modify, rather than replace, host RNA polymerase (such as *λ*), phages encoding dedicated nucleoid-compacting proteins^27^, or abortive-infection pathways that halt growth without phage synthesis^28^, can now be tested directly.

More broadly, viewing lytic infection through the physical reorganisation of the host interior links phage cell biology to a central question: how biological systems rapidly and completely redirect cellular biosynthetic capacity from biomass growth to heterologous production.

## Methods

### Strains, plasmids and phages

The TY009 reporter phage and infection assay were described by Wedd et al. Gene 10 encodes the capsid proteins gp10A and gp10B^8^. TY009 carries an mVenus NB expression cassette downstream of gene 10, with a copy of the *ϕ*_10_ promoter and the gene 10 ribosome binding site^8^. Transcriptional readthrough from the upstream gene 10 region can also contribute to reporter expression (Figure 1a). mVenus NB fluorescence is referred to as YFP throughout. TY013 carries a CFP gene in the place of the YFP gene of TY009.

SB8 is an *E. coli* K-12 MG1655 derivative lacking *motA*, and SB7 is SB8 with a constitutively expressed mCherry-mKate2 cassette at the *glmS* locus^29^. The plasmids pSC101 (low copy) and pBSII (high copy) each carry an mVenus gene behind a *ϕ*_10_ promoter.

Wedd *et al*. [8] describe the experimental protocols for the reference experiments, including the strains and reporter constructs, culture conditions and microfluidic setup.

### Microfluidics and microscopy

Cells were grown in mother machine microfluidic devices^30^ and imaged on a Nikon Ti2 inverted microscope equipped with a Perfect Focus System and a Hamamatsu C14440-20UP sCMOS camera. Phase-contrast images were acquired with transmitted LED illumination, and fluorescence was excited with single lines of a Lumencor Spectra III light source through a triple-band filter cube and channel-specific emission filters. Full acquisition parameters for all three datasets (each a single time-lapse acquisition) are listed in Table S1.

The reference dataset (Figures 1, 2, and 4) consists of SB7 and SB8 cells infected with TY009 or wild-type T7, imaged every 0.5 min in phase contrast and YFP through a 100× oil objective (numerical aperture 1.45; 0.065 *µ*m per pixel). The nucleoid dataset (Figure 3) consists of cells expressing HupA-mCherry, imaged every 2 min in phase contrast, mCherry and YFP through a 40× objective with 1.5× intermediate magnification (numerical aperture 0.95; 0.108 *µ*m per pixel). In the plasmid dataset (Figure 5), SB7 cells carrying no plasmid, pSC101 or pBSII grew in separate lanes of one device, were infected with TY013, and were imaged every 1 min in phase contrast, mCherry, YFP and CFP through the same 40× optical configuration.

### Image processing, segmentation and tracking

Time-lapse acquisitions were drift-registered on the phase-contrast channel (pystackreg), and individual growth trenches were detected and cropped into per-trench stacks using PyMMM. In the nucleoid dataset, uneven phase-contrast illumination and slow brightness drift were corrected prior to cropping by subtracting a smooth background surface fitted to the PDMS regions between trenches.

Cells were segmented in phase contrast with Omnipose^31^ using a model fine-tuned on trench images from the plasmid dataset. Each frame was segmented across an ensemble of 14 training checkpoints to supply candidate alternative masks during ambiguous contacts or divisions. Cells were tracked with chaintrack, which models each trench as an ordered one-dimensional chain anchored at the closed end and probabilistically balances exponential elongation, division, lysis, trench exit and explicit segmentation errors across a beam of lineage histories. In the reference dataset, morphological and phase-contrast features were measured on high-resolution 100× Omnipose masks matched to each tracked cell by maximum overlap (IoU ≥ 0.5), whereas YFP fluorescence was measured on the tracked masks. In both 40 × datasets, sub-pixel lateral chromatic offsets between fluorescence channels and phase contrast were estimated by mask-to-fluorescence cross-correlation and corrected prior to fluorescence extraction (Supplementary Note 1).

### Selection of lysing and uninfected cells

A cell was scored as lysing if its track ended inside the trench (away from the open exit) without dividing or merging, after phage arrival and before the end of imaging, following a minimum pre-lysis tracking duration. Lysis time *f*_lysis_ was placed at the first frame without the intact cell, so each frame *f* has time to lysis *t* = (*f* − *f*_lysis_) Δ*t*, where Δ*t* is the frame interval. Tracks exhibiting segmentation or tracking artefacts (abrupt frame-to-frame area jumps *>* 30%, putative broken tracks or fragmented trenches) were excluded automatically. In the nucleoid dataset, lysing HupA-mCherry cells were additionally required to show YFP expression and post-disappearance phase-contrast brightening with loss of mCherry signal; in the plasmid dataset, defocused frames and air-bubble frames were excluded.

Uninfected controls were drawn from the same acquisitions prior to phage arrival (or prior to reporter induction). Complete uninfected cell cycles spanned birth to division within 10 to 40 min (14 to 40 min at 2 min sampling) with birth and division lengths consistent with mother and daughter dimensions. In the nucleoid dataset, time-resolved uninfected comparisons used pre-phage masks from the same HupA-mCherry lineages matched to lysing cells by length (0.5 *µ*m bins). Final cohort sizes were 833 TY009 lysing cells (88 trenches; SB7 and SB8 pooled) and 537 uninfected cell cycles in the reference dataset; 201 lysing cells (57 trenches), 9,046 length-matched uninfected masks and 295 uninfected cell cycles in the nucleoid dataset; and 988, 763 and 507 lysing cells (107, 79 and 80 trenches) across the three lanes of the plasmid dataset (Supplementary Note 1).

### Cell maps and phase-contrast measures

To compare intracellular contrast across cell shapes, each cell’s phase-contrast image was resampled onto a 48 × 12 pole-to-pole by transverse grid following the smoothed cell centreline (Figure 2b; Supplementary Note 2). Quantitative measures used grids spanning 85% of the local cell width (avoiding the peripheral phase halo) and were evaluated over the inner 40 × 8 interior, normalised to each cell’s own early baseline. Interior brightening is the percentage change in the interior mean relative to baseline. Texture amplitude is the root-mean-square contrast of the interior after subtracting each column’s longitudinal mean.

Averaging this interior texture across columns yields the one-dimensional axial brightness profile, whose local peaks are scored by topographic prominence *p*_*k*_. Within each dataset (and per phage or microfluidic lane), the primary focus threshold *b* and second-focus threshold *b*_2_ were set to the 95th and 67th percentiles, respectively, of the tallest peak prominence *p*_1_ in uninfected cells. A cell had no focus if *p*_1_ ≤ *b*, and otherwise one focus plus one for each additional peak exceeding *b*_2_. Weighting each peak by its excess prominence *e*_*k*_ = max(*p*_*k*_ − *b*, 0) gave the continuous effective number of foci, *N*_f_ = ∑_*k*_ *e*_*k*_/ max_*k*_ *e*_*k*_ (*N*_f_ = 0 when no peak exceeded *b*). Population maps of phase-contrast change (Figures 2c and 2d) used 60%-width grids expressed as percentage change from −12 to −9 min before lysis, oriented so that the brighter half between −6 and −4 min appeared first.

### Growth rate, reporter fluorescence and event timing

Cell length *L* and width *W* were taken as the mask extent along its major and minor principal axes. Length trajectories were smoothed with a second-order Savitzky-Golay filter^32^ (3.5 min window in the reference dataset, 5 min in the plasmid dataset, and unsmoothed in the 2 min nucleoid dataset), and instantaneous growth rate was computed by central differences as *µ* = d ln *L*_s_/d*t*.

Reporter fluorescence was taken as the mean pixel intensity inside the cell mask minus the median non-cell trench background, and corrected for fluorophore maturation using a closed-form one-step model with assumed maturation half-times of 2 min for YFP (mVenus) and 9 min for CFP^33^ (Supplementary Note 4). To avoid modelling post-peak leakage, lysing cell traces were truncated after their peak prior to timing reporter induction.

Events were timed by a unified threshold-and-hold rule: an event began at the first frame of the earliest run of consecutive acquired frames staying past an empirical uninfected threshold (5th percentile for growth rate; 95th percentile for peak prominence, interior brightening, reporter fluorescence and nucleoid merging) for a fixed hold duration (3 min in the reference and plasmid datasets; 4 to 6 min in the nucleoid dataset; persisting to the trace peak for YFP and CFP rise). YFP saturation was defined as the first sustained run (≥ 2 min in the reference dataset; ≥ 4 min in the nucleoid dataset) during which the corrected YFP production rate *r*(*t*) = d*P*/d*t* reached at least 80% of the cell’s steady late-infection rate *r*_s_ (median over −4.5 to −1.5 min before lysis in the reference dataset, or the final two pre-peak points in the nucleoid dataset).

### Nucleoid analysis

In the nucleoid dataset (201 YFP-positive lysing HupA-mCherry cells in 57 trenches), nucleoid masses were counted from the smoothed axial mCherry profile on the cell map as peaks with prominence exceeding 10% of the profile maximum (Supplementary Note 5). Merging of bilobed nucleoids into a single central mass was timed using the ratio *C* of central-sixth to quarter-length mCherry intensity against length-matched 95th-percentile uninfected thresholds. Spatial correspondence between phase contrast and mCherry was measured by the axial Pearson correlation coefficient *r* (compared against length-matched shuffled cell pairs) and by peak-centred profiles aligned to the mCherry maximum.

### Plasmid perturbation analysis

The three lanes of the plasmid dataset (SB7, SB7 + pSC101 and SB7 + pBSII) were analysed separately. Because infection spanned longer timescales under plasmid perturbation, CFP traces were followed back through mother cells across each lineage, and CFP rise was timed by the same threshold-and-hold rule as YFP rise, against lane-specific thresholds (Supplementary Note 4). Growth arrest and focus onset used lane-specific pre-infection thresholds with 3 min holds, and texture amplitude was additionally normalised against length- and position-matched pre-infection reference cells from the same field of view. Cells remaining intact at the end of imaging were retained as right-censored observations in Kaplan-Meier estimates of event timing.

### Statistics and reproducibility

Each dataset comes from a single time-lapse acquisition; results have not been replicated in independent biological experiments. The cell is the unit of *n*, with trench counts reported alongside. Cells sharing a trench descend from the mother cell at its closed end; this intra-trench dependence was accounted for in time-series confidence intervals via 2,000 bootstrap resamples of whole trenches^34^ (and 500 cell-level bootstrap resamples for mean effective foci). Distributions are summarised as medians with interquartile ranges (25th to 75th percentile), proportions with 95% Wilson intervals, and censored event times with the Kaplan-Meier estimator. Each figure caption states the quantity shown by lines and shaded bands. No formal null-hypothesis tests were performed. All thresholds were calibrated from uninfected cells within the same acquisition, and empirical false-positive rates were evaluated on uninfected cycles. Cells were included solely by the stated rules, and representative single-cell examples were selected from cells meeting those classification criteria.

Quantitative features were measured directly from source image intensities, and display crops preserve native pixel aspect ratios. Projection and diffraction influence measurements of bacterial dimensions and fluorescence^21^, the visibility of intracellular foci can depend on optical focus, and segmentation training data and analysis thresholds can shift extracted mother-machine physiology^35^.

### Analysis software

Analysis used Python with NumPy, pandas, SciPy, scikit-image, scikit-learn, Zarr and Matplotlib^36–40^. Each figure is made by one notebook, which reads its cells from the per-trench image stores and their tracks, and saves every panel with a table of the data plotted in it. The notebooks are maintained at https://github.com/edokeefe35/Label-Free-Optical-Signatures-of-Viral-Infection.

## Declarations

### Author contributions

S.B. conceptualised the study based on initial experimental observations made by C.W. and directed subsequent experiments to investigate the underlying mechanisms. S.B. and A.K.M. developed the experimental strategy to investigate intracellular reorganisation during phage infection. A.K.M. designed and constructed the plasmids, performed the experiments and established the association between nucleoid compaction and phase-bright foci through plasmids. E.M.O’K. performed the initial systematic analysis of the microscopy data and developed the quantitative framework for characterising host physiological transitions during infection. G.H. and E.M.O’K refined the analytical methodology, performed reanalysis of the data and contributed to the interpretation and visualisation of the results. G.H., Y.L., and R.L. developed the cell-tracking pipeline and cell-segmentation model, respectively, used in this study. E.M.O’K., G.H. and S.B. wrote the manuscript and developed the figures. S.B. directed and supervised the study, shaped the scientific narrative and coordinated manuscript preparation. All authors contributed to reviewing and editing the manuscript.

### Funding and acknowledgements

This work was supported by a European Research Council (ERC) Consolidator Grant (PHYSIOPHAGE, Grant Number: G526637) under the European Union’s Horizon Europe research and innovation programme and an Engineering and Physical Sciences Research Council (EPSRC) New Investigator Award (EP/W032813/1), awarded to S.B. E.O’K. was supported by a summer research bursary from the Physics of Life Network (PoLNET). C.W. and A.K.M. were supported by EPSRC doctoral studentships through the Centre for Doctoral Training in Sensor Technologies for a Healthy and Sustainable Future (EP/S023046/1). G.H was supported by a United Arab Emirates University (UAEU) startup grant (Grant number: G00005906) and a UAEU College of Science internal research grant (Grant number: G00005829). We thank Dr Temur Yunusov from Dr Diana Fusco’s laboratory for constructing the TY013 reporter phage and the original pBSII plasmid constructs. The plasmid constructs were subsequently adapted by Aparna Kaaraal Mohan to establish the competing phage-directed gene expression systems on plasmids of different copy numbers used in this study.

### Competing interests

The authors declare no competing interests.

## Supporting Information

**Table S1:**
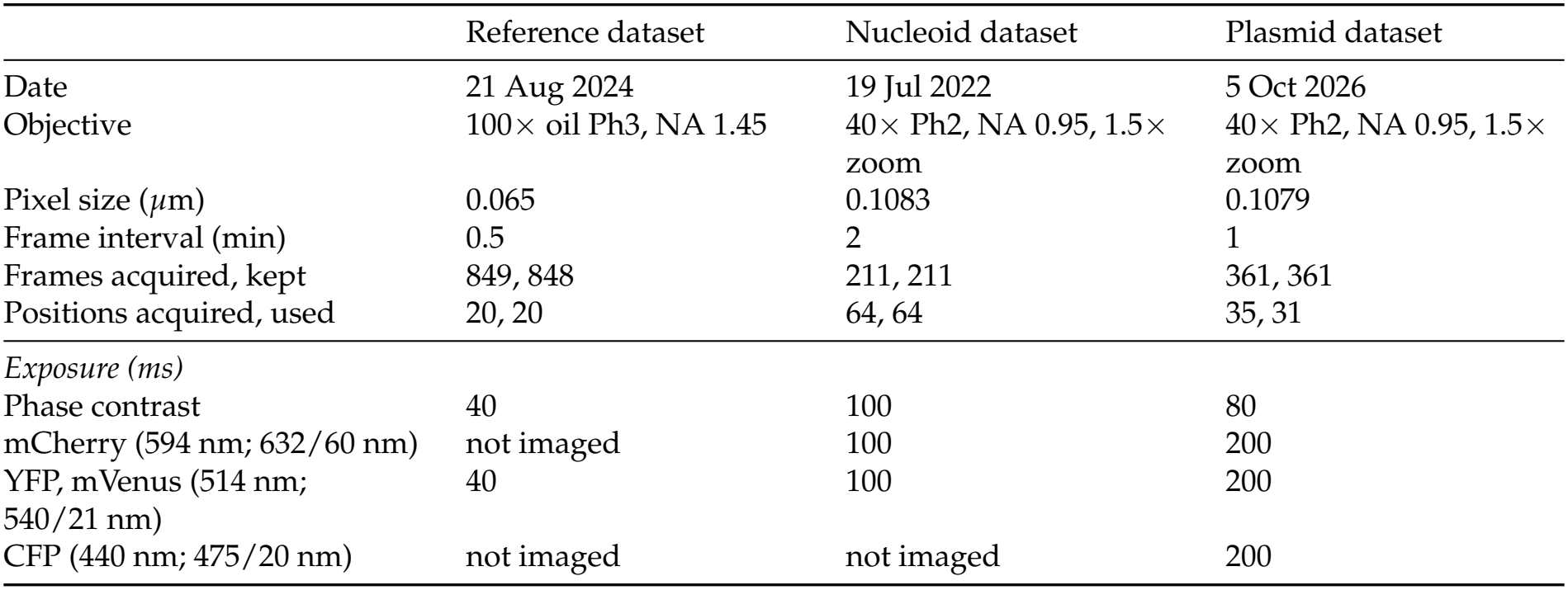
Acquisition parameters of each dataset. All three datasets were imaged on a Nikon Ti2 inverted microscope equipped with a Perfect Focus System, a Hamamatsu C14440-20UP sCMOS camera and a Lumencor Spectra III light source with a triple-band filter cube. Each fluorescence channel is listed with its excitation line and emission filter.

|  | Reference dataset | Nucleoid dataset | Plasmid dataset |
|---|---|---|---|
| Date | 21 Aug 2024 | 19 Jul 2022 | 5 Oct 2026 |
| Objective | 100× oil Ph3, NA 1.45 | 40× Ph2, NA 0.95, 1.5× zoom | 40× Ph2, NA 0.95, 1.5× zoom |
| Pixel size (µm) | 0.065 | 0.1083 | 0.1079 |
| Frame interval (min) | 0.5 | 2 | 1 |
| Frames acquired, kept | 849, 848 | 211, 211 | 361, 361 |
| Positions acquired, used | 20, 20 | 64, 64 | 35, 31 |
| *Exposure (ms)* |  |  |  |
| Phase contrast | 40 | 100 | 80 |
| mCherry (594 nm; 632/60 nm) | not imaged | 100 | 200 |
| YFP, mVenus (514 nm; 540/21 nm) | 40 | 100 | 200 |
| CFP (440 nm; 475/20 nm) | not imaged | not imaged | 200 |

## Supplementary Notes on Methods

### Supplementary Note 1: Image processing, tracking and quality control

#### Trench extraction and pre-processing

Time-lapse movies were drift-corrected by frame-to-frame translational registration on the phase-contrast channel (`pystackreg`), and individual growth trenches were automatically detected, rotationally aligned where needed, and cropped into per-trench OME-Zarr stacks with closed ends oriented at the top (PyMMM). In the nucleoid dataset, uneven spatial illumination across the field of view and slow temporal brightness drift were corrected prior to cropping by subtracting a thin-plate smoothing surface fitted to the PDMS regions between trenches, referenced to the experiment-wide median background.

#### Cell segmentation

Phase-contrast images were segmented with Omnipose^31^ using a model fine-tuned from the pretrained phase-contrast weights on 489 curated trench frames from the plasmid dataset (ground-truth masks transferred from mCherry fluorescence and split 80/10/10% by trench into training, validation and test sets). Before inference, per-trench pixel intensities were normalised to the 1st to 99th percentile range. Cell masks were reconstructed from network distance and flow fields by hysteresis thresholding and flow-affinity clustering, discarding fragments smaller than 1.75 *µ*m^2^. To supply candidate alternative segmentations during ambiguous cell contacts or divisions, each frame was segmented across an ensemble of 14 training checkpoints (one primary segmentation and 13 alternatives). Because the reference dataset was imaged at higher magnification (0.065 *µ*m per pixel versus 0.108 *µ*m per pixel), images were downsampled to match the training pixel size for tracking segmentation and upsampled back. In the reference dataset, morphological and phase-contrast measurements were extracted from dedicated 100 × Omnipose masks matched to each tracked cell by maximum overlap (IoU ≥ 0.5), whereas YFP fluorescence was measured on the tracked masks.

#### Tracking

Cells were tracked with chaintrack, which models each mother-machine trench as an ordered one-dimensional chain anchored at the closed end. Between consecutive frames, cells elongate exponentially and divide with length-dependent probability, or may lyse, exit through the open end, or go transiently undetected for up to three frames. Predicted chains are aligned to segmented masks under a probabilistic cost model (negative log-likelihoods) incorporating cell length, inter-cell spacing, and explicit segmentation errors (over-segmentation, under-segmentation, missed masks, and substitutions from the alternative Omnipose checkpoints). A beam of 40 candidate lineage histories is retained so that subsequent frames resolve earlier ambiguities. Dataset-specific growth rates, division-length distributions and geometric noise terms were fitted without labels on a subset of trenches per acquisition; appearance-consistency terms (intensity or local pattern correlation, width stability and brief open-end re-entry) were included where informative. Fragments too short to represent newborn cells and masks displaced off the trench axis were excluded prior to tracking. Tracks and full processing configurations are provided with the published dataset.

#### Chromatic shift correction

In the two 40 × acquisitions (nucleoid and plasmid datasets), sub-pixel lateral offsets between fluorescence channels and phase contrast were corrected before fluorescence extraction. For each trench, the offset was estimated from the time-aggregated 2D cross-correlation between background-subtracted fluorescence images and binary cell masks, refined to sub-pixel accuracy by parabolic interpolation. Because the chromatic shift varies smoothly across the field of view, a linear trend was fitted across trenches within each field (with iterative outlier rejection) and used to replace noisy per-trench estimates. Fluorescence images were shifted onto the phase-contrast coordinates by linear interpolation. No chromatic correction was required in the 100× reference dataset.

#### Lysis identification, quality control and uninfected controls

Across all datasets, a cell was scored as lysing if its track ended inside the trench (away from the open exit) without dividing or merging, after phage arrival and before the end of imaging, following a minimum pre-lysis tracking duration (at least 10 to 20 min depending on frame interval). Lysis time *f*_lysis_ was defined as the first frame in which the cell was absent, placing each measurement at time to lysis

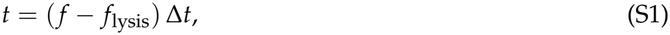

where Δ*t* is the frame interval. Cells exhibiting tracking or segmentation artefacts were excluded automatically, including abrupt frame-to-frame area jumps (*>* 30%), putative broken tracks (a new track appearing immediately downstream of a terminated track, or unphysical displacement towards the closed end), and in the plasmid dataset, trenches containing more than five unparented interior track starts.

Two dataset-specific quality controls were applied. In the nucleoid dataset, lysing HupA-mCherry cells were further required to be continuously tracked for 20 min prior to lysis without tracker-inserted splits, to show detectable YFP expression, and to display physical confirmation of lysis at the last mask position over the subsequent three frames (median phase-contrast ratio *>* 1.3 and residual mCherry ratio *<* 0.5). In the plasmid dataset, transiently defocused frames (identified by a drop in horizontal phase-contrast gradient along the static trench walls below 80% of the field-of-view reference) and frames affected by air bubbles were excluded; cells remaining intact at the end of imaging were retained as right-censored observations for Kaplan-Meier analyses.

Uninfected control distributions and event thresholds were obtained from the same acquisitions prior to phage arrival (or prior to reporter induction). Complete uninfected cell cycles were required to span birth to division within 10 to 40 min (14 to 40 min in the 2 min-interval nucleoid acquisition) and to satisfy mother-daughter length conservation (birth length 35 to 65% of mother division length; division length 80 to 120% of summed daughter birth lengths). In the nucleoid dataset, time-resolved uninfected baselines were constructed from pre-phage masks of the same HupA-mCherry lineages matched to lysing cells by length (0.5 *µ*m bins). Together, these criteria yielded 833 TY009 lysing cells (88 trenches; SB7 and SB8 pooled) and 537 uninfected cell cycles in the reference dataset; 201 lysing cells (57 trenches), 9,046 length-matched uninfected masks (916 cells) and 295 uninfected cell cycles in the nucleoid dataset; and 988, 763 and 507 lysing cells (107, 79 and 80 trenches) across the SB7, SB7 + pSC101 and SB7 + pBSII lanes of the plasmid dataset.

### Supplementary Note 2: Cell-coordinate maps and phase-contrast focus metrics

#### Cell-coordinate maps

To compare intracellular phase contrast across cells of varying length, width and curvature, each cell image was resampled onto a normalised 48 × 12 pole-to-pole by transverse coordinate grid (the *cell map*; Figure 2b and Figure S1). The cell centreline **c**(*s*) was extracted from the binary mask contour (`cell-regionprops`), resampled at 1-pixel arc-length intervals, smoothed with a Gaussian kernel (*σ* = 0.26 *µ*m), and oriented with row 0 nearest the closed end of the trench. Projecting mask pixels onto the extended centreline and smoothing the outermost lateral edges along *s* yielded the local midline offset *m*(*s*) and half-width *h*(*s*).

The 48 longitudinal rows were spaced uniformly between points inset by 1.5 px from each pole (capped at one-fifth of cell length), and the 12 transverse columns were placed at fractional offsets

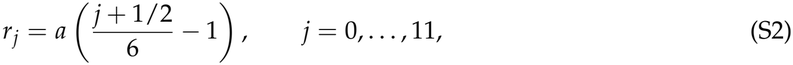

spanning a fraction *a* of the local cell width. Grid coordinates were defined perpendicular to the centreline as

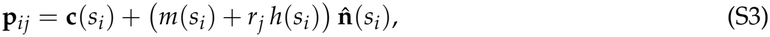

where 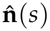 (*s*) is the unit normal to **c**(*s*), and intensities were sampled by bilinear interpolation to produce the map *M*_*ij*_. Restricting the grid inside the mask boundary avoided interference from the bright phase-contrast halo at the cell periphery, which dims as the interior brightens. Quantitative phase-contrast measures used maps spanning 85% of the local width (*a* = 0.85), whereas population maps of spatial change (Figures 2c and 2d) used 60% (*a* = 0.60). All interior metrics were evaluated over the *map interior*, comprising the inner *N*_r_ = 40 rows and inner *N*_c_ = 8 columns (excluding four rows at each pole and two columns at each side, covering roughly 10 to 90% of cell length).

**Figure S1:**
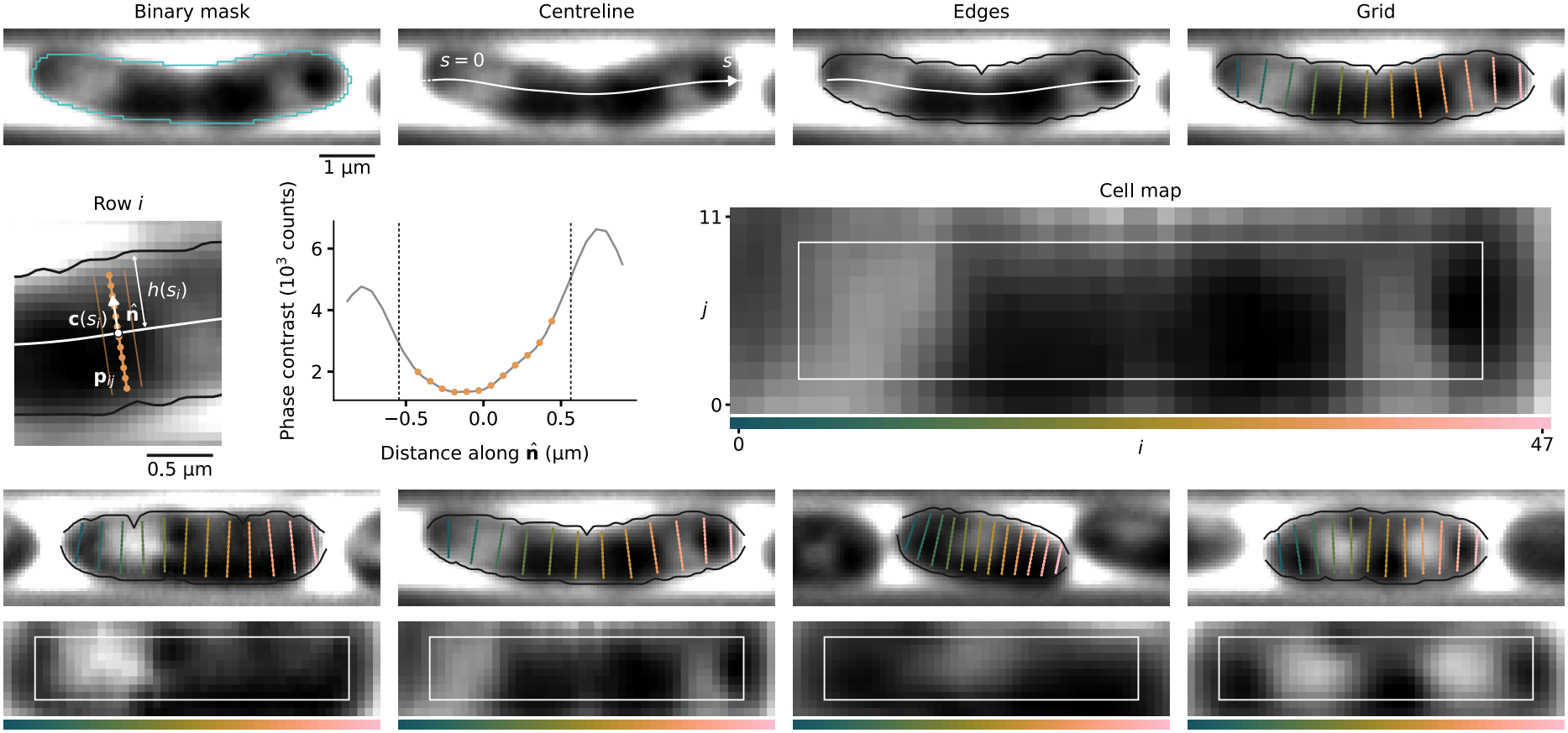
Construction of the cell map. Top, one cell 1.5 min before lysis with its binary mask, smoothed centreline **c**(*s*), smoothed edges and sampling grid (*a* = 0.85; every fourth row drawn, coloured by position along the cell). Middle, one grid row enlarged, showing the unit normal 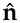, the half-width *h*(*s*_*i*_) and a grid point **p**_*ij*_; the phase contrast along that row, with the 12 sampled values (dots) between the cell edges (dashed lines); and the resulting 48 × 12 map with the map interior outlined. Bottom, cells of different length, curvature and orientation, each with its map.

#### Baseline normalisation and interior brightening

To account for cell-to-cell variation in baseline optical contrast, phase-contrast metrics were referenced to each cell’s own early baseline, defined over the first quarter of its mapped trajectory (bounded between 5 and 10 frames in the reference dataset). Let *Ī*(*t*) denote the mean intensity of the map interior at time *t* and *Ī*_0_ its mean over the baseline frames. Interior brightening was defined as the percentage change

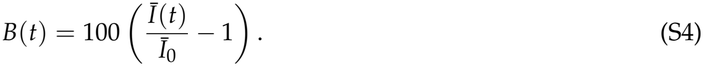

#### Texture amplitude, axial profiles and focus metrics

Let *S* denote the mean of the full cell map over the baseline frames. Subtracting each interior column’s longitudinal mean removes transverse shading gradients and yields the normalised interior texture field,

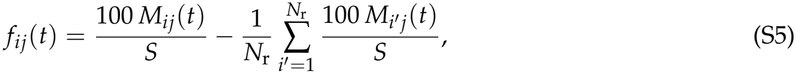

for *i* = 1, …, *N*_r_ and *j* = 1, …, *N*_c_. Texture amplitude was defined as the root-mean-square contrast across the interior,

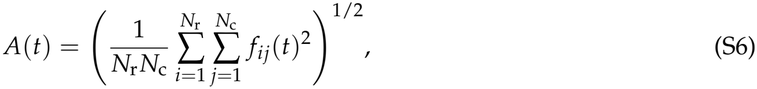

expressed as a percentage of baseline brightness. In the plasmid dataset, where cells varied in length and trench position across lanes, texture amplitude was additionally expressed as the percentage change Δ*A* = 100 (*A*/*Ã*_ref_ − 1) relative to the median of the 50 nearest pre-infection reference frames from the same field of view, matched by cell length and position along the trench.

Averaging *f*_*ij*_(*t*) transversely across the *N*_c_ interior columns produced the one-dimensional axial brightness profile

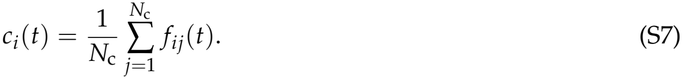

Local maxima of *c*_*i*_(*t*) were quantified by their topographic prominence *p*_*k*_ (the height of peak *k* above the higher of the two lowest valleys separating it from a taller peak on either side), with *p*_1_ ≥ *p*_2_ ≥ … denoting the sorted prominences (*p*_1_ = 0 if no peak was present).

Focus detection thresholds were calibrated empirically from uninfected cells within each dataset (and separately per phage or microfluidic lane). The primary focus threshold *b* and second-focus threshold *b*_2_ were set to the 95th and 67th percentiles, respectively, of *p*_1_ across all uninfected frames (for example, *b* = 58.7% and *b*_2_ = 47.1% for TY009 in the reference dataset). A cell was classified as having no focus if *p*_1_ ≤ *b*, and otherwise 1 + # {*k* ≥ 2 : *p*_*k*_ *> b*_2_} foci (grouped into 0, 1 or *>* 1 foci at 1.5 min before lysis). Each focus position was recorded as its fractional coordinate along the cell from the pole nearer the closed end of the trench.

To capture focus multiplicity continuously, each peak was weighted by its excess prominence above threshold, *e*_*k*_ = max(*p*_*k*_ − *b*, 0), defining the effective number of foci as

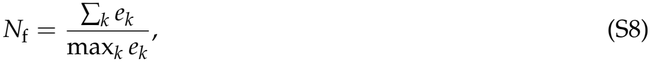

with *N*_f_ = 0 when no peak exceeded *b* (giving *N*_f_ = 1 for a single focus and *N*_f_ = 2 for two equally prominent foci). Spatial asymmetry was quantified from the summed peak prominences in the two halves of the axial profile (*L* and *R*) as *α* = |*L* − *R*|/(*L* + *R*).

#### Population maps of phase-contrast change

To visualise average spatial reorganisation across cells (Figures 2c and 2d), each lysing cell’s 60%-width maps were expressed as percentage change relative to its own mean map 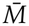 from −12 to −9 min before lysis,

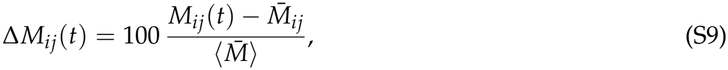

where 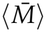 is the spatial mean of 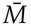. Because foci develop at arbitrary poles, cells were oriented end-to-end so that the half exhibiting the larger mean change between − 6 and − 4 min appeared first. Population kymographs show the cross-cell median of Δ*M*_*ij*_(*t*) within each focus-count group, averaged across columns.

### Supplementary Note 3: Development of the phase-contrast focus detector

#### Synthetic phase-contrast movies

We first used simulated movies to ask whether changes in cell length and the appearance of a bright intracellular region could be recovered when their timing was known. We prescribed growth arrest and focus onset separately, so that either could occur first. The conditions illustrated in Figure S2 include continued growth without a focus, growth arrest without a focus, and both orderings of growth arrest and focus formation.

Cells were represented as rods with rounded ends. Cell length increased during growth, and arrest was introduced by smoothly reducing the elongation rate. The rendered cell was darker than its surroundings and contained a bright peripheral halo. Where a focus was prescribed, a localised bright region was added inside the cell and strengthened over time using a gaussian blur. The rendered image was convolved with a Gaussian point spread function and combined with a background and pixel noise. Comparing the same frame before and after these steps shows how optical blur changes the contrast profile that can be measured along the cell. A later version of the model extended this rendering to a mother machine trench containing several cells.

**Figure S2:**
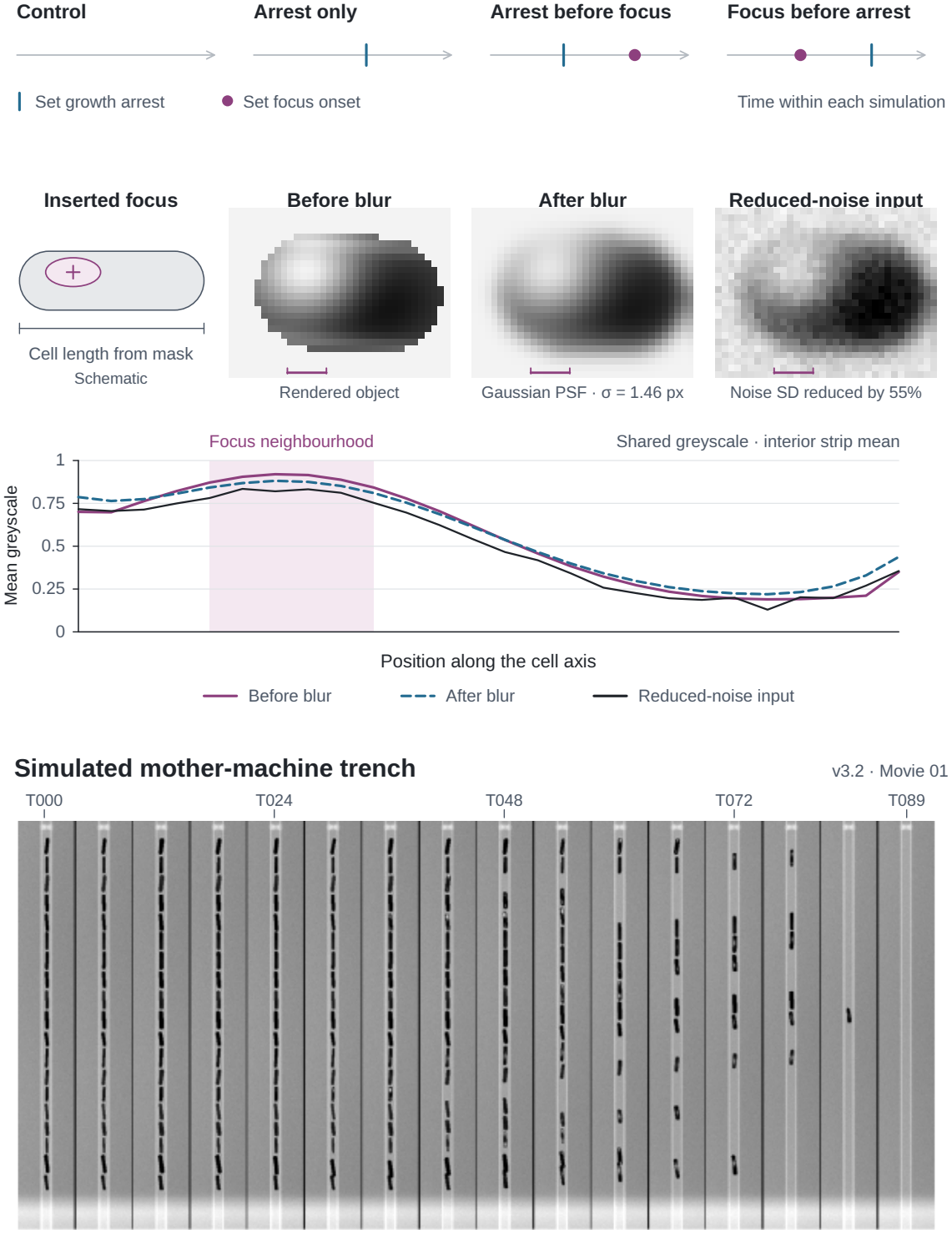
Simulation of phase-contrast focus formation. (a) Prescribed event order in four illustrated conditions. Blue ticks mark growth arrest, and purple dots mark the onset of the inserted focus. (b) Schematic of an inserted focus and the same simulated cell at frame 24 before optical blur, after convolution with a Gaussian point-spread function (*σ* = 1.46 px), and after adding noise. The noise standard deviation was reduced by 55% for the example shown. The traces give mean greyscale along an interior strip on a common scale, with the focus neighbourhood shaded. (c) Successive frames from a simulated mother-machine trench generated with the earlier multi-cell model. Labels indicate frame numbers.

#### Original brightness and spatial organisation detector on real data

The original detector measured two aspects of the phase contrast signal separately. Brightness evidence quantified increases in local and axial contrast relative to the cell’s early baseline. Spatial organisation quantified how the highest local contrast values were distributed within the cell. For the latter, the detector ranked pixels within an inner cell mask by their local intensity residual and retained the highest 12%. A group of nearby pixels gave a smaller radius of gyration, while the area and perimeter of the largest connected group described its compactness. The spatial score also included features that allowed the detector to identify two separated regions.

A focus call required both scores to reach their respective thresholds for at least two consecutive frames. After identifying the first qualifying run, the detector looked back for an earlier rise in the combined score to estimate onset. In the representative cell, brightness exceeded its threshold for several minutes while the spatial score remained below its threshold (Figure S3). The cell subsequently developed a localised bright region, and both scores passed their thresholds. The main analyses use the axial peak-prominence measure described in Supplementary Note 2.

**Figure S3:**
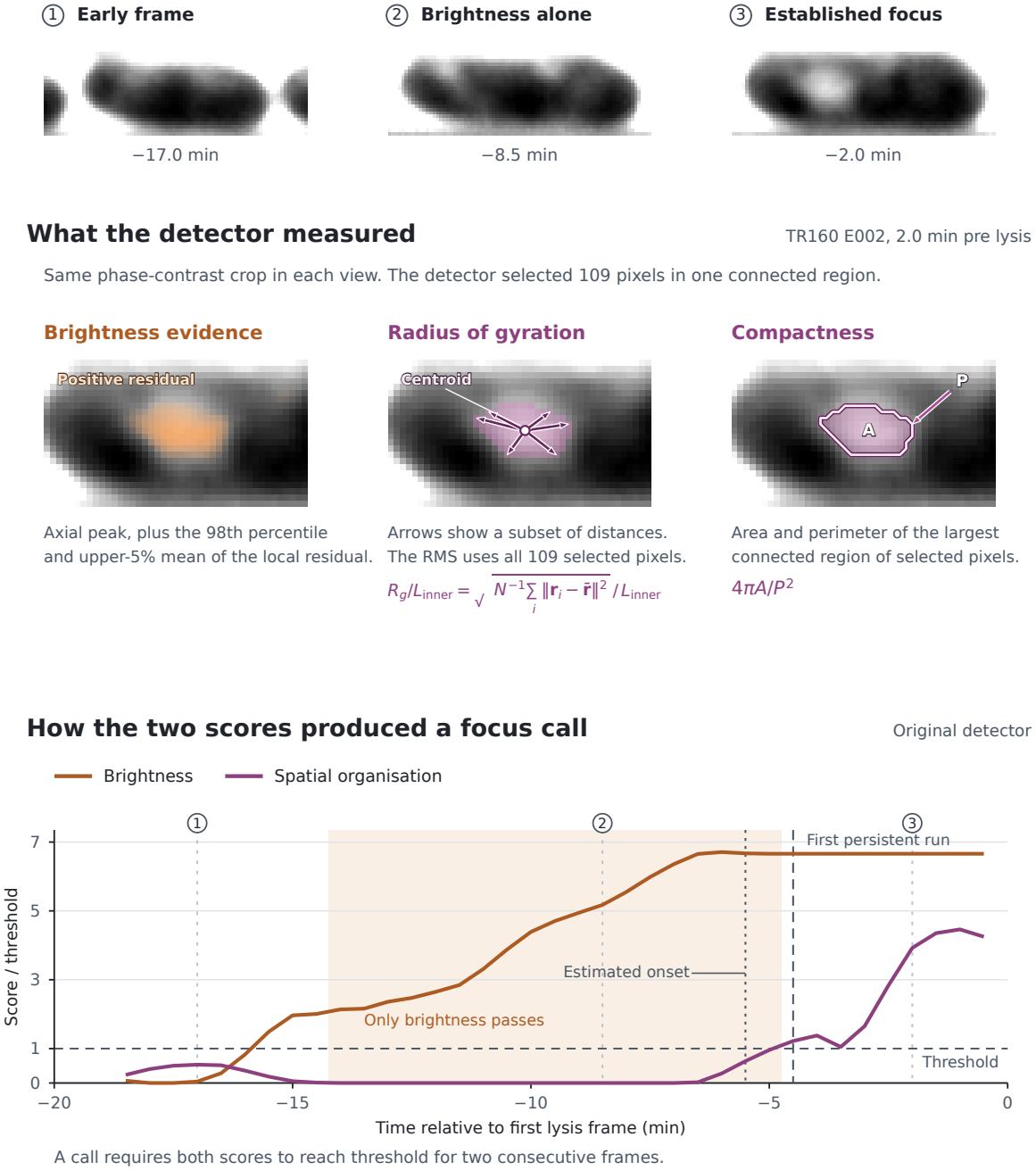
Brightness and spatial organisation in the original focus detector. (a) Phase-contrast images of cell TR160 E002 at 17.0, 8.5 and 2.0 min before lysis. At 8.5 min before lysis, only brightness passed its threshold. A localised focus was visible by 2.0 min before lysis. (b) Three overlays on the same phase-contrast crop at 2.0 min before lysis. Amber shows the positive local intensity residual. Arrows run from the measured centroid to a subset of the selected pixels, and the radius of gyration uses all 109 selected pixels. The outline marks the connected region used to measure area *A* and perimeter *P* for compactness. (c) Brightness and spatial organisation scores divided by their respective thresholds. The shaded interval marks frames in which only brightness passed its threshold. The first qualifying run began 4.5 min before lysis, and the estimated onset was 5.5 min before lysis. Numbered markers correspond to the frames in (a).

### Supplementary Note 4: Fluorescence maturation correction and event-time detection

#### Reporter fluorescence and maturation correction

Cell fluorescence was calculated as the mean pixel intensity inside the cell mask *M*_*c*_(*t*) minus the image background *B*(*t*), taken as the median of non-zero pixels outside all cell masks in the trench:

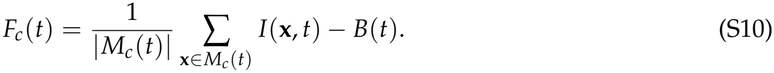

Because newly synthesised fluorescent proteins require time to mature into a fluorescent state, observed fluorescence *F*(*t*) lags behind actual reporter synthesis^33^. Maturation was modelled as a single first-order step in which dark protein *D* is synthesised at rate *s*(*t*) and matures into fluorescent protein *F* at rate *k* = ln 2/*t*_1/2_, while cell growth at rate *µ* dilutes both species:

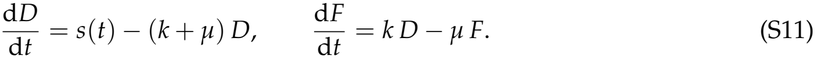

Total synthesised protein *P* = *D* + *F* follows in closed form as

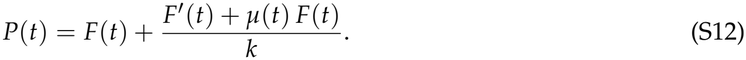

*F*(*t*) and its time derivative *F*^*′*^(*t*) were estimated using a second-order Savitzky-Golay filter^32^ (window 3.5 min in the reference dataset, 7 min in the plasmid dataset and 10 min in the nucleoid dataset), and the dilution rate *µ* = d ln *A*/d*t* was estimated similarly from the log mask area *A*. We used literature maturation half-times of *t*_1/2_ = 2 min for mVenus (YFP) and *t*_1/2_ = 9 min for CFP^33^.

To assess the sensitivity of maturation correction and rise timing to realistic experimental noise, ramp rates and misspecified maturation half-times (0.5× to 2× the assumed *t*_1/2_), we tested the procedure on synthetic CFP trajectories simulated under the ODE model with empirical additive and signal-proportional noise matched to each plasmid lane.

#### Growth rate and threshold-based event timing

Cell length *L* and width *W* were measured as the extent of each binary mask along its major and minor principal axes. Length trajectories were smoothed with a second-order Savitzky-Golay filter (3.5 min window in the reference dataset, 5 min in the plasmid dataset, and unsmoothed at the 2 min sampling interval of the nucleoid dataset), and instantaneous growth rate was computed by central differences as

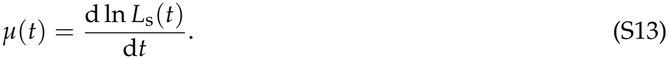

Events were timed using a shared threshold-and-hold rule. Thresholds were set empirically from uninfected cells of the same dataset (and per microfluidic lane in the plasmid dataset): the 5th percentile for growth rate and the 95th percentile for upper-bound signals (tallest peak prominence *p*_1_, interior brightening *B*, maturation-corrected reporter fluorescence *P* (YFP or CFP), and the nucleoid merging index *C*). An event began at the first frame of the earliest run of consecutive acquired frames lasting at least the hold duration while remaining past threshold. In the reference dataset, holds were 3 min for growth arrest, brightening onset and focus onset, and at least 1 min persisting to the trace peak for YFP rise. In the 2 min-interval nucleoid dataset, holds were 4 min for growth arrest, YFP rise (persisting to peak) and nucleoid merging, and 6 min for focus onset. In the plasmid dataset, growth arrest and focus onset each required a 3 min hold (with excluded defocus or bubble frames breaking a hold), and CFP rise a 2 min hold persisting to the trace peak. Because infection spanned longer timescales under plasmid perturbation, CFP traces in this dataset were followed back through mother cells across each lineage. Event times are reported as minutes before lysis, *T* = −*t*.

YFP saturation (Figure 3i and Figure 4) marked when the reporter production rate *r*(*t*) = d*P*/d*t* (central differences of maturation-corrected YFP) reached steady production. Each cell’s steady rate *r*_s_ was defined as its median production rate over −4.5 to −1.5 min before lysis in the reference dataset (or the final two points before the trace peak in the nucleoid dataset). YFP saturation was defined as the earliest run of at least 2 min (4 min in the nucleoid dataset) with *r*(*t*) ≥ 0.8 *r*_s_.

### Supplementary Note 5: Nucleoid compaction and alignment with phase contrast

#### Nucleoid mass counting and compaction

For each HupA-mCherry cell, mCherry fluorescence was sampled onto the 48 × 12 cell-coordinate map (Supplementary Note 2). Averaging across all 12 transverse columns and smoothing longitudinally with a Gaussian kernel of width *σ* = 1 grid row yielded the axial nucleoid profile *m*(*s*), where *s* ∈ [0, 1] runs from pole to pole. A nucleoid mass was defined as a local maximum of *m*(*s*) whose topographic prominence exceeded 10% of max_*s*_ *m*(*s*), ensuring adjacent masses were separated by a valley at least 10% deep. The nucleoid peak position was defined as the location of max_*s*_ *m*(*s*).

To time the compaction of bilobed nucleoids into a single central mass (Figure 3i), we defined the centre-to-quarter intensity ratio

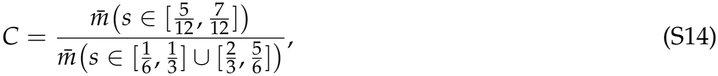

comparing mean mCherry intensity in the central sixth of the cell against the two sixths centred on the quarter-length positions. Cells with one mass in each half exhibit *C <* 1, whereas cells with a single central mass exhibit *C >* 1. Because baseline *C* varies strongly with cell length in growing bacteria, nucleoid merging was timed when *C* exceeded the 95th percentile of length-matched uninfected masks (0.5 *µ*m bins) for at least 4 min (Supplementary Note 4).

#### Spatial correlation and alignment with phase contrast

Unsmoothed axial profiles of phase contrast and mCherry were obtained by averaging each 48 × 12 cell map transversely across all 12 columns while omitting four rows (one-twelfth of cell length) at each pole. Spatial correspondence within each frame was quantified by the Pearson correlation coefficient *r* between the two profiles (Figure 3f). As a negative spatial control, each cell’s phase-contrast profile was correlated with the mCherry profile of a randomly selected cell from the same 0.5 *µ*m length bin. For uninfected cell-cycle trajectories (Figure 3f), complete pre-phage cycles (295 cycles) were grouped into five equal fractional cell-cycle intervals.

For length-matched uninfected baselines across time to lysis (Figures 3d and 3g), each lysing cell frame was paired with the corresponding summary (median, quartiles or single-mass fraction) of pre-phage uninfected masks in its 0.5 *µ*m length bin; for peak-centred profiles (Figure 3e), uninfected masks were weighted inversely by their bin count to match the length distribution of lysing cells. Centred profiles were constructed by normalising each inter-polar profile to its own mean, aligning its coordinate origin to max_*s*_ *m*(*s*), converting to physical distance using cell length, and interpolating onto a common grid from − 2.5 to 2.5 *µ*m in 0.1 *µ*m steps. For single-cell alignment 2 min before lysis (Figure 3c), colocalisation was scored as the fraction of cells whose tallest phase-contrast peak lay within one-twelfth of cell length of the mCherry maximum, benchmarked against random cross-cell permutations.

## Notes

### Competing Interest Statement

The authors have declared no competing interest.

## References

1. Bakshi, S., Siryaporn, A., Goulian, M. & Weisshaar, J. C. Superresolution imaging of ribosomes and RNA polymerase in live Escherichia coli cells. Molecular Microbiology 85, 21–38. doi:10.1111/j.1365-2958.2012.08081.x (2012).

2. Bakshi, S., Choi, H. & Weisshaar, J. C. The spatial biology of transcription and translation in rapidly growing Escherichia coli. Frontiers in Microbiology 6. doi:10.3389/fmicb.2015.00636 (2015).

3. Bakshi, S., Choi, H., Mondal, J. & Weisshaar, J. C. Time-dependent effects of transcription- and translation-halting drugs on the spatial distributions of the Escherichia coli chromosome and ribosomes. Molecular Microbiology 94, 871–887. doi:10.1111/mmi.12805 (2014).

4. Trinh, J. T., Shao, Q., Guan, J. & Zeng, L. Emerging heterogeneous compartments by viruses in single bacterial cells. Nature Communications 11, 3813. doi:10.1038/s41467-020-17515-8 (2020).

5. Corroyer-Dulmont, S. et al. Subcellular reorganization upon phage infection reveals stepwise assembly of viral particles from membrane-associated precursors. Nature Communications 17, 4711. doi:10.1038/s41467-026-71181-w (2026).

6. McAllister, W. T. & Barrett, C. L. Roles of the Early Genes of Bacteriophage T7 in Shutoff of Host Macromolecular Synthesis. Journal of Virology 23, 543–553. doi:10.1128/jvi.23.3.543-553.1977 (1977).

7. McAllister, W. T. & Wu, H. L. Regulation of transcription of the late genes of bacteriophage T7.Proceedings of the National Academy of Sciences 75, 804–808. doi:10.1073/pnas.75.2.804 (1978).

8. Wedd, C. et al. Single-cell imaging of the lytic phage life cycle in bacteria. Cell Systems, 101763. doi:10.1016/j.cels.2026.101763 (2026).

9. Kiss, B. et al. Imaging the Infection Cycle of T7 at the Single Virion Level. International Journal of Molecular Sciences 23, 11252. doi:10.3390/ijms231911252 (2022).

10. Kannoly, S. et al. Single-Cell Approach Reveals Intercellular Heterogeneity in Phage-Producing Capacities. Microbiology Spectrum 11, e02663–21. doi:10.1128/spectrum.02663-21 (2023).

11. Zernike, F. Phase contrast, a new method for the microscopic observation of transparent objects. Physica 9, 686–698. doi:10.1016/S0031-8914(42)80035-X (1942).

12. Valkenburg, J. A. & Woldringh, C. L. Phase separation between nucleoid and cytoplasm in Escherichia coli as defined by immersive refractometry. Journal of Bacteriology 160, 1151–1157. doi:10.1128/jb.160.3.1151-1157.1984 (1984).

13. Cabrera, J. E., Cagliero, C., Quan, S., Squires, C. L. & Jin, D. J. Active Transcription of rRNA Operons Condenses the Nucleoid inEscherichia coli: Examining the Effect of Transcription on Nucleoid Structure in the Absence of Transertion. Journal of Bacteriology 191, 4180–4185. doi:10.1128/jb.01707-08 (2009).

14. Libby, E. A., Roggiani, M. & Goulian, M. Membrane protein expression triggers chromosomal locus repositioning in bacteria. Proceedings of the National Academy of Sciences 109, 7445–7450. doi:10.1073/pnas.1109479109 (2012).

15. Spahn, C. et al. The nucleoid of rapidly growing Escherichia coli localizes close to the inner membrane and is organized by transcription, translation, and cell geometry. Nature Communications 16, 3732. doi:10.1038/s41467-025-58723-4 (2025).

16. Savalia, D., Robins, W., Nechaev, S., Molineux, I. & Severinov, K. The Role of the T7 Gp2 Inhibitor of Host RNA Polymerase in Phage Development. Journal of Molecular Biology 402, 118–126. doi:10.1016/j.jmb.2010.07.012 (2010).

17. Tabib-Salazar, A. et al. Full shut-off of Escherichia coli RNA-polymerase by T7 phage requires a small phage-encoded DNA-binding protein. Nucleic Acids Research 45, 7697–7707. doi:10.1093/nar/gkx370 (2017).

18. Parry, B. R. et al. The Bacterial Cytoplasm Has Glass-like Properties and Is Fluidized by Metabolic Activity. Cell 156, 183–194. doi:10.1016/j.cell.2013.11.028 (2014).

19. Bera, P., Wasim, A., Bakshi, S. & Mondal, J. Protein translation can fluidize bacterial cytoplasm.PNAS Nexus 3, pgae532. doi:10.1093/pnasnexus/pgae532 (2024).

20. Fisher, J. K. et al. Four-Dimensional Imaging of E. coli Nucleoid Organization and Dynamics in Living Cells. Cell 153, 882–895. doi:10.1016/j.cell.2013.04.006 (2013).

21. Hardo, G., Li, R. & Bakshi, S. Quantitative microbiology with widefield microscopy: navigating optical artefacts for accurate interpretations. npj Imaging 2, 26. doi:10.1038/s44303-024-00024-4 (2024).

22. Sadowski, P. D. & Kerr, C. Degradation of Escherichia coli B deoxyribonucleic acid after infection with deoxyribonucleic acid-defective amber mutants of bacteriophage T7. Journal of Virology 6, 149–155. doi:10.1128/JVI.6.2.149-155.1970 (1970).

23. Center, M. S., Studier, F. W. & Richardson, C. C. The Structural Gene for a T7 Endonuclease Essential for Phage DNA Synthesis. Proceedings of the National Academy of Sciences 65, 242–248. doi:10.1073/pnas.65.1.242 (1970).

24. Mitsunobu, H., Zhu, B., Lee, S.-J., Tabor, S. & Richardson, C. C. Flap Endonuclease Activity of Gene 6 Exonuclease of Bacteriophage T7. Journal of Biological Chemistry 289, 5860–5875. doi:10.1074/jbc.m113.538611 (2014).

25. Kiro, R. et al. Gene product 0.4 increases bacteriophage T7 competitiveness by inhibiting host cell division. Proceedings of the National Academy of Sciences 110, 19549–19554. doi:10.1073/pnas.1314096110 (2013).

26. Molshanski-Mor, S. et al. Revealing bacterial targets of growth inhibitors encoded by bacteriophage T7. Proceedings of the National Academy of Sciences 111, 18715–18720. doi:10.1073/pnas.1413271112 (2014).

27. Son, B. et al. A phage-encoded nucleoid associated protein compacts both host and phage DNA and derepresses H-NS silencing. Nucleic Acids Research 49, 9229–9245. doi:10.1093/nar/gkab678 (2021).

28. Lopatina, A., Tal, N. & Sorek, R. Abortive Infection: Bacterial Suicide as an Antiviral Immune Strategy. Annual Review of Virology 7, 371–384. doi:10.1146/annurev-virology-011620-040628 (2020).

29. Bakshi, S. et al. Tracking bacterial lineages in complex and dynamic environments with applications for growth control and persistence. Nature Microbiology 6, 783–791. doi:10.1038/s41564-021-00900-4 (2021).

30. Wang, P. et al. Robust Growth of Escherichia coli. Current Biology 20, 1099–1103. doi:10.1016/j.cub.2010.04.045 (2010).

31. Cutler, K. J. et al. Omnipose: a high-precision morphology-independent solution for bacterial cell segmentation. Nature Methods 19, 1438–1448. doi:10.1038/s41592-022-01639-4 (2022).

32. Savitzky, A. & Golay, M. J. E. Smoothing and Differentiation of Data by Simplified Least Squares Procedures. Analytical Chemistry 36, 1627–1639. doi:10.1021/ac60214a047 (1964).

33. Balleza, E., Kim, J. M. & Cluzel, P. Systematic characterization of maturation time of fluorescent proteins in living cells. Nature Methods 15, 47–51. doi:10.1038/nmeth.4509 (2018).

34. Efron, B. Bootstrap Methods: Another Look at the Jackknife. The Annals of Statistics 7, 1–26. doi:10.1214/aos/1176344552 (1979).

35. Thiermann, R. et al. Tools and methods for high-throughput single-cell imaging with the mother machine. eLife 12, RP88463. doi:10.7554/eLife.88463 (2024).

36. Harris, C. R. et al. Array programming with NumPy. Nature 585, 357–362. doi:10.1038/s41586-020-2649-2 (2020).

37. Virtanen, P. et al. SciPy 1.0: fundamental algorithms for scientific computing in Python. Nature Methods 17, 261–272. doi:10.1038/s41592-019-0686-2 (2020).

38. Van der Walt, S. et al. scikit-image: image processing in Python. PeerJ 2, e453. doi:10.7717/peerj.453 (2014).

39. Pedregosa, F. et al. Scikit-learn: Machine Learning in Python. Journal of Machine Learning Research 12,2825–2830 (2011).

40. Hunter, J. D. Matplotlib: A 2D Graphics Environment. Computing in Science & Engineering 9, 90–95. doi:10.1109/mcse.2007.55 (2007).

